# Expanded AIS in Large Human Cortical Pyramidal Neurons Accelerates Action Potentials

**DOI:** 10.64898/2026.12.11.773196

**Authors:** S.L.W. Driessens, A. Tiszlavicz, E. Bakos, H.A. Marteijn, B.E. Marin, S. Idema, N. Verburg, D.P. Noske, G. Hutoczki, B. Kampa, H. Koch, K. Lamsa, N.A. Goriounova, H.D. Mansvelder

## Abstract

Rapid and precise action potential (AP) generation in cortical circuits has been linked to higher cognitive abilities. Compared with rodents, the human supragranular layers 2/3 (L2/3) contain a more diverse population of excitatory pyramidal neurons. Notably, large pyramidal neurons in deep layer 3 (L3) exhibit fast AP initiation and are selectively vulnerable in cognitive disorders. However, the cellular mechanisms underlying the fast AP generation remain poorly understood. Here, we investigated how structural and functional properties of the axon initial segment (AIS) contribute to fast AP onset kinetics in human neocortical L2/3 pyramidal neurons obtained from neurosurgical resections. We found that AP onset rapidity varied with cortical depth and cell size, reaching its highest values in large L3 pyramidal neurons. These neurons exhibited larger AIS dimensions and increased NaV1.6 expression. Biophysical modeling identified AIS diameter as a major determinant of AP rise speed, particularly in larger neurons, whereas AIS length predominantly influenced AP initiation timing. Consistent with these predictions, electrophysiological recordings revealed an association between faster AP onset kinetics and larger AIS diameters. Our findings suggest that size-dependent AIS scaling in human L2/3 pyramidal neurons represents a cellular adaptation that supports rapid AP generation.

## Introduction

The expansion of the human neocortex is disproportionately driven by the evolutionary enlargement of supragranular layers 2 and 3 (L2/3), positioning these layers as a primary neural substrate for human cognitive specialization and complex cortical processing (*1–3*). Within human L2/3, the population of excitatory pyramidal neurons exhibits remarkable biological diversity, displaying pronounced continuous gradients in somatic size, dendritic arborization complexity, and transcriptomic identity depending on the cell location along the pial-to-white-matter axis (*4–7*).

Especially the deep portion of layer 3 of human cortex contains highly distinctive neuron types with complex and large dendritic arborizations, including long-range projection neurons that are selectively depleted in Alzheimer’s disease (*5*, *8–10*). Extensive dendritic arborization and fast action potential signaling in these neurons has been linked to higher cognitive ability in human subjects (*4*, *6*). While extensive dendritic enlargement significantly expands the surface area available for integrating synaptic inputs, it inherently introduces biophysical challenges in the soma. A large dendritic arbor imposes a large somato-dendritic capacitive load, which could dampen membrane voltage responses and impair input–output processing efficiency (*11*, *12*). To maintain high computational processing under stringent physical constraints, larger neurons could require specialized biophysical adaptations to ensure fast and reliable spike generation. Indeed, human pyramidal neurons outperform their rodent counterparts in tracking rapid and repetitive input currents with fidelity (*13*, *14*). *In vivo* recordings from the human cortex show that individual neurons can sustain high firing rates (30–50 Hz) during demanding cognitive tasks, memory consolidation, and conceptual encoding (*15*, *16*), highlighting the importance of fast and precise neuronal signaling.

To sustain persistent, high-frequency information processing with minimal signal degradation and temporal imprecision, human neurons must rely on fast and precise action potential generation mechanisms. In sharp contrast to smaller superficial L2 neurons, deep, morphologically complex L3 pyramidal neurons characteristically initiate narrow action potential (AP) waveforms with steep upstrokes (fast rise speed) and rapid onset kinetics (*4*, *17*). Such morphologically complex and rapid-spiking L3 pyramidal neurons are a distinctive feature of the primate cortex with no equivalent neuronal population identified in rodents. Besides rapid spike initiation, the AP waveform in human pyramidal neurons exhibits greater AP waveform stability during prolonged high-frequency discharge compared to the pronounced spike-broadening observed in rodent L2/3 neurons (*18*). Fast AP onset kinetics and waveform stability could act as complementary mechanisms, preserving signal processing capacity and computational reliability during sustained activity. From a biophysical standpoint, compartmental modeling suggests that the somato-dendritic impedance load of large human neurons facilitates rapid somatic AP onset kinetics through a dynamic somatic-axonal load-decoupling mechanism (*19*).

Despite these insights into somato-dendritic biophysics, action potentials originate within the axon initial segment (AIS), a highly specialized sub-cellular domain that concentrates the highest density of voltage-gated ion channels (VGICs) necessary for spike initiation (*20*). In rodent neuron models and computational simulations, structural variations in AIS length, position, and diameter have been widely established as key regulators of neuronal output through their effects on AP initiation and firing properties (*21–25*). However, the contribution of AIS geometry to AP waveform characteristics, particularly the rapid and strong AP rise speed in human pyramidal neurons, remains largely unexplored, with existing empirical data restricted to human interneurons and non-human neuronal subtypes (*26–28*).

Given the extensive morphological and functional diversity across human L2/3 pyramidal neurons, we systematically investigated cell size-associated variations in AIS structure and evaluated their role in shaping AP kinetics. Here, we demonstrate that morphologically larger human L2/3 pyramidal neurons possess expanded AIS surface area and altered AIS geometry. By combining computational modeling based on human neuronal data acquired from whole-cell patch-clamp recordings and AIS morphometry, we identify structural and functional AIS properties that support rapid AP initiation and steep upstrokes in morphologically complex supragranular pyramidal neurons of the human neocortex.

## Results

### Large pyramidal neurons exhibit accelerated action potential initiation

Human pyramidal neurons exhibit a fast, AP rise speed, a property associated with cognitive ability (*4*, *18*). However, the human L2/3 pyramidal neuron population is structurally diverse, displaying increasing size and morphological complexity along the pial-to-white-matter axis (Fig. 1A-II) (*6*, *7*). Biophysically realistic models of human neurons predicted that AP rise speed positively correlates with neuron size (*4*, *19*), yet this remains experimentally unverified. To investigate whether AP rise speeds are faster in larger human supragranular pyramidal neurons (PNs), we performed whole-cell patch-clamp recordings, evoking APs with short 3-ms current injections at rheobase (Fig. 1B). Neurons were filled with biocytin for morphological visualization and assigned to a specific cortical layer (Fig. 1A-II). We combined the Allen Institute for Brain Science (AIBS) cell-type database of L2/3 pyramidal neurons (diamonds; Berg et al., 2021) and our experimental unprofiled samples (open circles) to investigate layer differences in AP rise speed. Deeper located L3 (25-100% of L2/3 cortical depth) pyramidal neurons showed increased AP rise speed compared to the smaller L2 (0-25%) (*1*) PNs (Fig. 1C; Linear Mixed-Effects Regression (LMER): β=42.33, p=0.002). Given that PN size increases with cortical soma depth, we investigated the relationship between normalized soma depth in L2/3 and the maximum rise speed. This revealed a significant positive relationship, indicating that neurons located deeper in L2/3 show increased AP rise speed (Fig. 1-D; LMER: β=76.29, p=0.005). Berg et al. (2021) described distinct transcriptomic PN types (t-types) located in the human supragranular layers. Comparing maximum rise speed between t-types indicated faster rise speeds in the large L3 t-types (Fig. S1). Within L3 or L2 neuronal populations no differences were found, confirming that AP rise speed is mainly driven by cell depth rather than transcriptomic identity.

**Figure 1.**
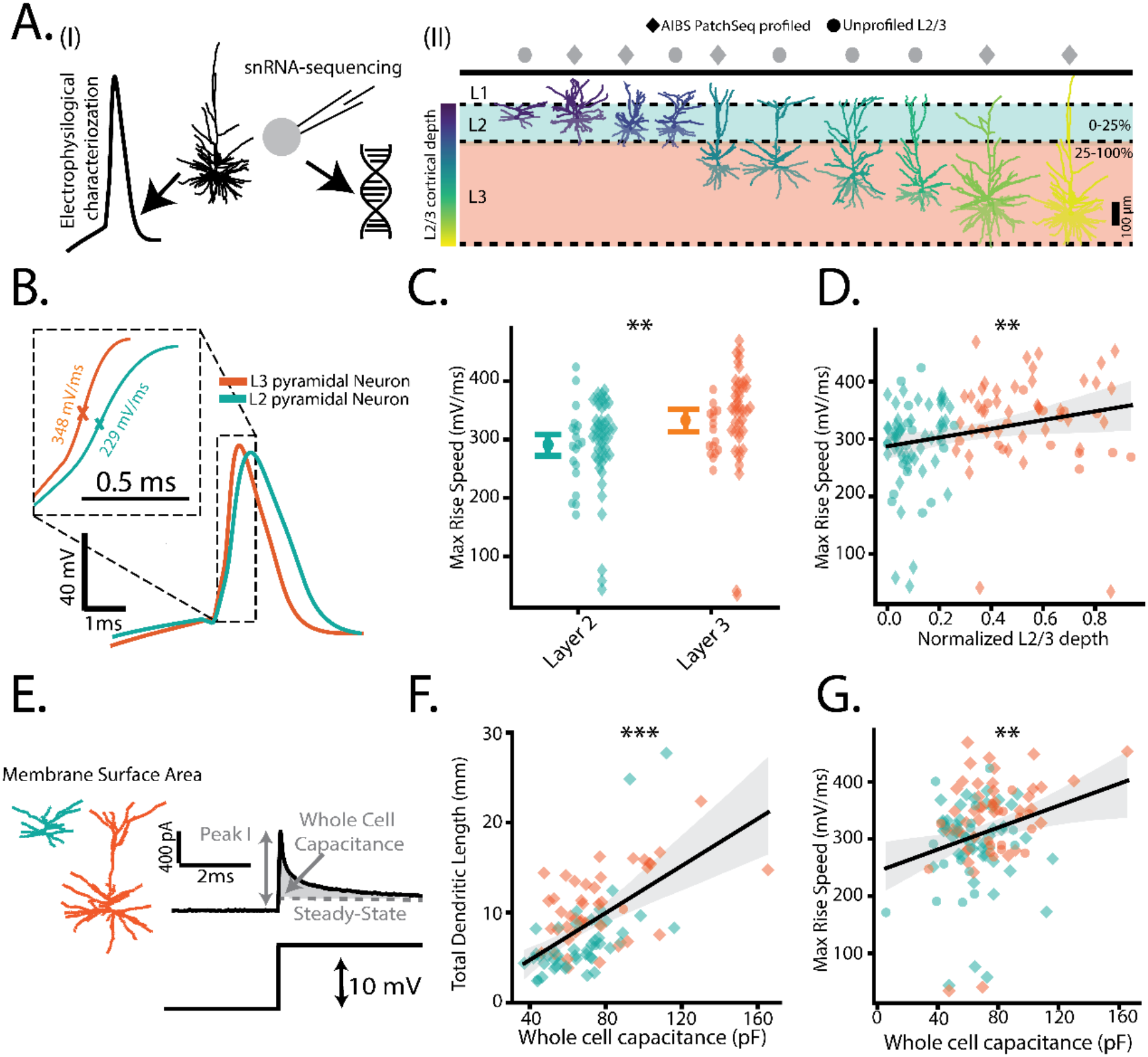
Larger human L2/3 pyramidal neurons show faster AP rise speeds. **(A)** (I) Schematic illustration of the triple modality Patch-Seq workflow to achieve electrophysiological characterization, morphology and genetic profiling. (II) Example illustrations of biocytin-reconstructed neurons from the AIBS Patch-Seq profiled Human L2/3 pyramidal neurons database (diamonds) and unprofiled human L2/3 pyramidal neurons (circles). Heatmap colors indicate cortical soma depth. **(B)** Example traces of a L2 (green) and L3 (orange) pyramidal neuron firing at 3-ms rheobase current injection. Inset highlights differences in maximum rise speed. **(C)** Comparison of max rise speed between L2 and L3 pyramidal neurons (LMER: β=42.33, p=0.002), here and after: circles indicate unprofiled L2/3 pyramidal neurons, diamonds indicate samples acquired from the AIBS cell types database. **(D)** Relationship between max rise speed and normalized cortical soma depth (LMER: β=76.29, p=0.005). **(E)** Example illustration of capacitance measurement calculated from a 10 mV depolarizing voltage step and the corresponding current response. **(F)** Positive correlation of the cell capacitance and total dendritic length of whole-cell recorded pyramidal neurons (PNs) (LMER: β=0.131, p<0.001). **(G)** Positive relationship between maximum AP rise speed and cell capacitance (LMER: β=0.96, p=0.003). N numbers C-D = AIBS Patch-Seq profiled: L2 = 46, L3=41. Unprofiled L2/3: L2=19, L3=16. N numbers F= AIBS Patch-Seq Profiled: L2=45, L3=41. Unprofiled L2/3: L2=2, L3=1. N numbers G: AIBS Patch-Seq profiled: L2=45, L3=41. Unprofiled L2/3: L2=19, L3=16.*** P<0.001 ** P<0.01 * P<0.05

To test whether these larger L3 neurons are also electrically larger, capacitance of the soma and the larger proximal dendrites was calculated from a 10 mV voltage step (Fig. 1E). Indeed, neurons with wider dendrites and greater total dendritic length were also electrically larger, showing higher capacitance values (Fig. 1F; LMER: β=0.131, p<0.001). Finally, whole-cell capacitance correlated strongly with AP rise speed (Fig. 1G; LMER: β=0.96, p=0.003), indicating that electrically larger human L2/3 neurons display accelerated AP rise speed.

### Increased AP onset kinetics in large L2/3 neurons reflects AIS contribution

Our previous computational modeling (*19*) demonstrated that the expanded somato-dendritic compartment of larger human neurons imposes an increased electrical load on AIS-generated AP currents, thereby influencing the kinetics of somatic AP initiation and rise. However, whether intrinsic AIS properties contribute to the rapid AP upstroke in human supragranular pyramidal neurons is unclear. Having established that human L3 pyramidal neurons exhibit accelerated AP rise speeds compared to L2 neurons, we investigated whether AIS properties differ between L2 and L3, and whether they correlate with the physical and electrical dimensions of pyramidal neurons. The AIS is the primary site of AP initiation and is enriched in VGICs (*20*) . Despite the high density of voltage-gated sodium channels in the AIS of adult human neurons(*29*) , how its structural and functional properties contribute to AP initiation and upstroke kinetics in human pyramidal neurons remains unknown.

To evaluate AIS involvement in cell size-dependent AP variations, we analyzed AP onset rapidity as a proxy for the initial acceleration of the AP upstroke generated in the AIS (*30*, *31*). Onset rapidity was calculated using a linear fit to the first derivative of the membrane potential at 40 mV/ms over the initial 40 µs (Fig. 2A) and it correlated strongly with AP rise speed (Fig. 2B; LMER: β=0.074, p<0.0001). We observed substantial variance in AP onset rapidity across both L2 and L3 neurons (ranging from 10 to 30 ms⁻¹), with no significant difference between layers (Fig. 2C; LMER: β=2.087, p=0.24). Nevertheless, AP onset rapidity correlated positively with whole-cell capacitance across L2/3 (Fig. 2D; LMER: β=0.12, p=0.003), suggesting that neurons with greater electrical capacitance exhibit faster AP onset kinetics, irrespective of their somatic location within the cortical layers.

**Figure 2.**
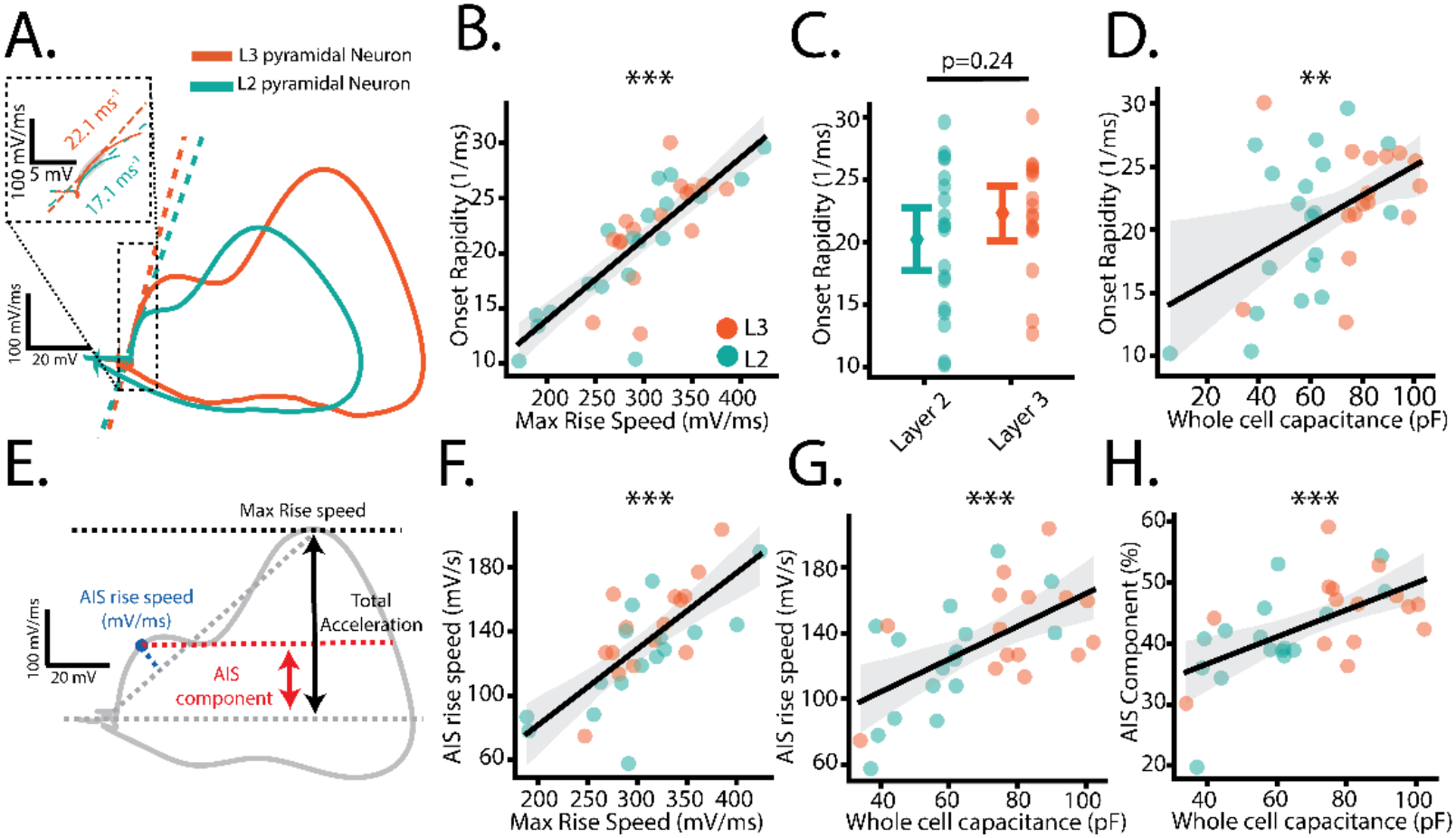
Large human L2/3 pyramidal neurons show increased AP onset rapidity reflecting AIS contributions to the somatic AP. **(A)** Phase-plane shows example traces of the first derivative of the membrane potential (ordinate) plotted against the membrane potential (abscissa), inset shows a zoomed-in window of onset rapidity fitting in the first 40µs after membrane potential derivative reaches 40mV/ms. Green, L2 neuron; orange, L3 neuron. **(B)** Positive correlation of onset rapidity and maximum AP rise speed (LMER: β=0.074, p<0.0001) for N=19 L2 (green) and N=16 L3 (orange). **(C)** There is no difference in onset rapidity between pyramidal neurons with somata located in L2 and L3. (LMER: β=2.087, p=0.235) for N=19 L2 (green) and N=16 L3 (orange) pyramidal neurons. Estimator and whiskers indicate mean +-95 CI (bootstrapped) **(D)** Positive relationship between cell capacitance and onset rapidity (LMER: β=0.12, p=0.003) for N=19 L2 (green) and N=16 L3 (orange). **(E)** Phase-plane plot illustrating the definitions of AIS rise speed (blue) and AIS component (red). AIS rise speed was determined at the biphasic kink, identified by the maximum perpendicular chord distance from AP threshold to maximum rise speed. The AIS component was calculated as the percentage contribution of the AIS component to the total AP rising phase. **(F)** Positive relationship between maximum AP rise speed and AIS rise speed (LMER:β=0.48, p<0.001). **(G)** Positive relationship between AIS rise speed and whole-cell capacitance (LMER:β=0.47, p<0.001). **(H)** Positive relationship between whole-cell capacitance and AIS component (LMER:β=0.22, p<0.001). For L2 N=19 and L3 N=16 pyramidal neurons. *** P<0.001** P<0.01 * P<0.05

To isolate the proportional contribution of the AIS to the somatic AP, we quantified the maximum AIS rise speed (*26*, *32*) , here identified as the point on the AP’s rising phase where the trace deviates most from a straight line connecting the start of the rise to the peak of dV/dt (perpendicular chord distance), and measured the contribution of this initial component to total AP acceleration (Fig. 2E). Much like onset rapidity, maximum AIS rise speed correlated strongly with maximum somatic AP rise speed (Fig. 2F; LMER: β=0.48, p<0.001) and whole-cell capacitance (Fig. 2G; LMER: β=0.47, p<0.001).

Finally, proportional AIS acceleration (maximum AIS rise speed/maximum somatic rise speed; Fig. 2E) revealed a strong positive correlation with whole-cell capacitance (Fig. 2H; LMER: β=0.22, p<0.001), indicating greater AIS engagement during AP initiation and acceleration in larger L2/3 pyramidal neurons. Together, these findings suggest that the AIS plays a more prominent role in AP initiation in larger human pyramidal neurons, potentially reflecting structural adaptations and heightened sodium channel densities.

### Large human L2/3 pyramidal neurons show increased AIS dimensions

To examine whether accelerated AP onset kinetics in large L2/3 pyramidal neurons result from structural AIS adaptations, we evaluated AIS morphology across cortical layers 2 and 3 in human brain tissue. Multiple random regions of interest (ROIs) within L2/3 were selected from immunofluorescent stained sections to assess morphological diversity (Fig. 3A), using βIV-spectrin and NeuN as immunofluorescent markers for the AIS and soma, respectively. Measurements of AIS lengths and diameters in 3D confocal microscopy stacks were calculated and used to estimate the total AIS surface area (Fig. 3A-III). We found AIS surface areas to be significantly larger in L3 pyramidal neurons compared to L2 pyramidal neurons (Fig. 3B-I; LMER: β=35.44, p=0.003). Since we found heightened AP onset rapidities in electrically larger neurons (Fig. 2D), we tested whether anatomically measured somatic size scales with AIS surface area. Maximal somatic cross-sectional area correlated strongly with AIS surface area in both L2 and L3 pyramidal neurons (Fig. 3B-II; L2: β=0.45, p<0.001; L3: β=0.36, p<0.001), indicating that the AIS size scales with soma size. To distinguish the respective contributions of AIS length and diameter, we compared AIS length, initial diameter, and terminal diameter between layers 2 and 3. Interestingly, we found that between L2 and L3 pyramidal neurons, only AIS diameter differed between the layers (Fig. 3-D-E I; LMER: β=0.38, 0.25, p<0.01; Fig. 3C-I; LMER: β=2.14, p=0.17). However, when we looked within the L2 and L3 pyramidal neuron populations, there was a correlation between soma area and AIS length (Fig. 3C-II: LMER; L2:β=0.04, p<0.001; L3:β=0.02, p=0.002). Both initial AIS diameter (Fig. 3D-II: LMER; L2: β=0.005, p<0.001; L3: β=0.005, p<0.001), measured near the cell body, and terminal AIS diameter correlated strongly with soma size (Fig. 3E-II: LMER: L2: β=0.003, p<0.001; L3: β=0.002, p<0.001). Together, these findings demonstrate that AIS geometry scales with somatic size in human L2/3 PNs, potentially contributing to AP rise kinetics.

**Figure 3.**
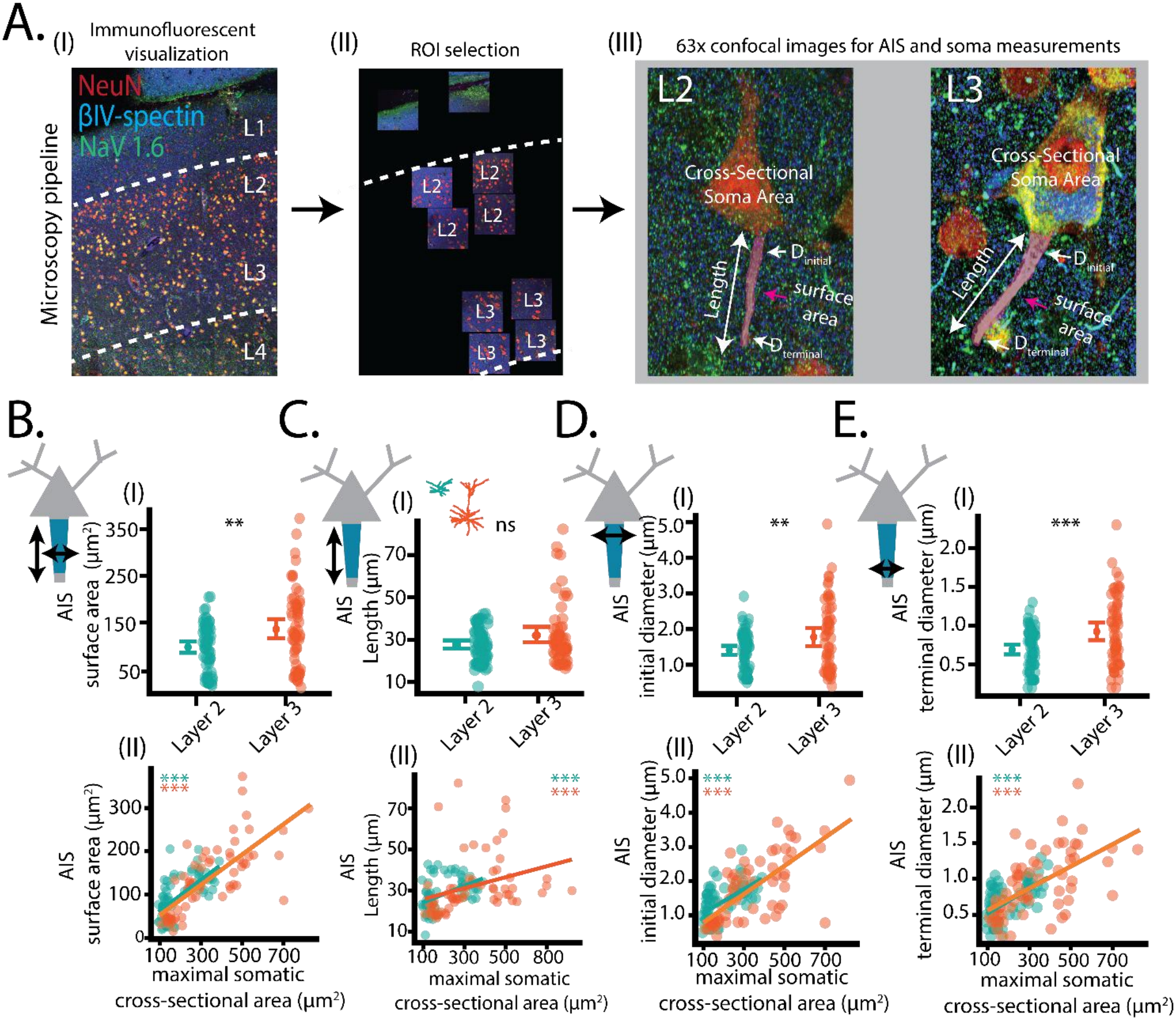
Large L2/3 pyramidal neurons show increased AIS dimensions. **(A)** (I) Example of a human cortical slice stained for NeuN (red), βIV-spectrin (blue) and NaV1.6 (green). Dashed lines indicate the L1/L2 and the L3/L4 borders. (II) Example of zoomed (63x) ROIs for single AIS selections. (III) Example of an L2 neuron and a L3 neuron: AIS length, initial and terminal diameter, and soma surface area in a collapsed z-stack image. Soma cross-sectional area is shown in the image. AIS length was measured in 3D.**(B)** (I) Larger AIS surface area in L3 versus L2 PNs (LMER: β= 35.442, p=0.003). (II) Positive relationship between AIS surface area and soma size (LMER L2: β=0.45, p<0.001, L3: β=0.36, p<0.001). **(C)** (I) Comparison of AIS lengths between superficial and deep L2/3 pyramidal neurons showed no difference (LMER: β=2.14, p=0.17). (II) Relation between AIS length and soma-area revealed positive correlations for both L2 and L3 pyramidal neurons (LMER; L2 β=0.04, p<0.001; L3 β=0.02, p=0.002). **(D)** (I) Comparison of initial AIS diameter between L2 and L3 pyramidal neurons (LMER: β=0.38, p=0.006). (II) Positive relationship between AIS initial diameter and soma size (surface area) (LMER L2: β=0.005, p<0.001, L3: β=0.005, p<0.001). **(E)** (I) Wider AIS terminal diameter in layer 3 PNs (LMER β=0.25, p<0.001). (II) Positive relationship between AIS terminal diameter and soma area (LMER; L2: β=0.003, p<0.001, L3: β=0.002, p<0.001). For all panels: L2 N=66, L3 N=62

### L3 pyramidal neurons show increased NaV1.6 channel levels

Because large human L3 pyramidal neurons possess an expanded AIS membrane, we tested whether this additional surface area harbors a higher abundance of voltage-gated sodium channels (VGSCs). In our analysis of the Berg et al. (2021) human Patch-Seq dataset (Fig. 4A) (*5*) , single-cell SCN8A (NaV1.6) sodium channel alpha-subunit expression levels correlated positively with AP rise speed (Fig. 4B; LMER: β=29.20, p=0.01) and trended positively with total dendritic length (Fig. 4C; LMER: β=1.36, p=0.08). To evaluate whether large L3 pyramidal neurons exhibit an increased density of NaV1.6 protein at the AIS, we performed fluorescence immunohistochemical staining for NaV1.6, a voltage-gated low-threshold sodium channel enriched at the AIS (Fig. 4D) (*27*, *29*) . Consistent with earlier work of Tian et al. (2014), NaV1.6 fluorescence increased along the AIS in a proximal-to-distal gradient (Fig. 4E).

**Figure 4.**
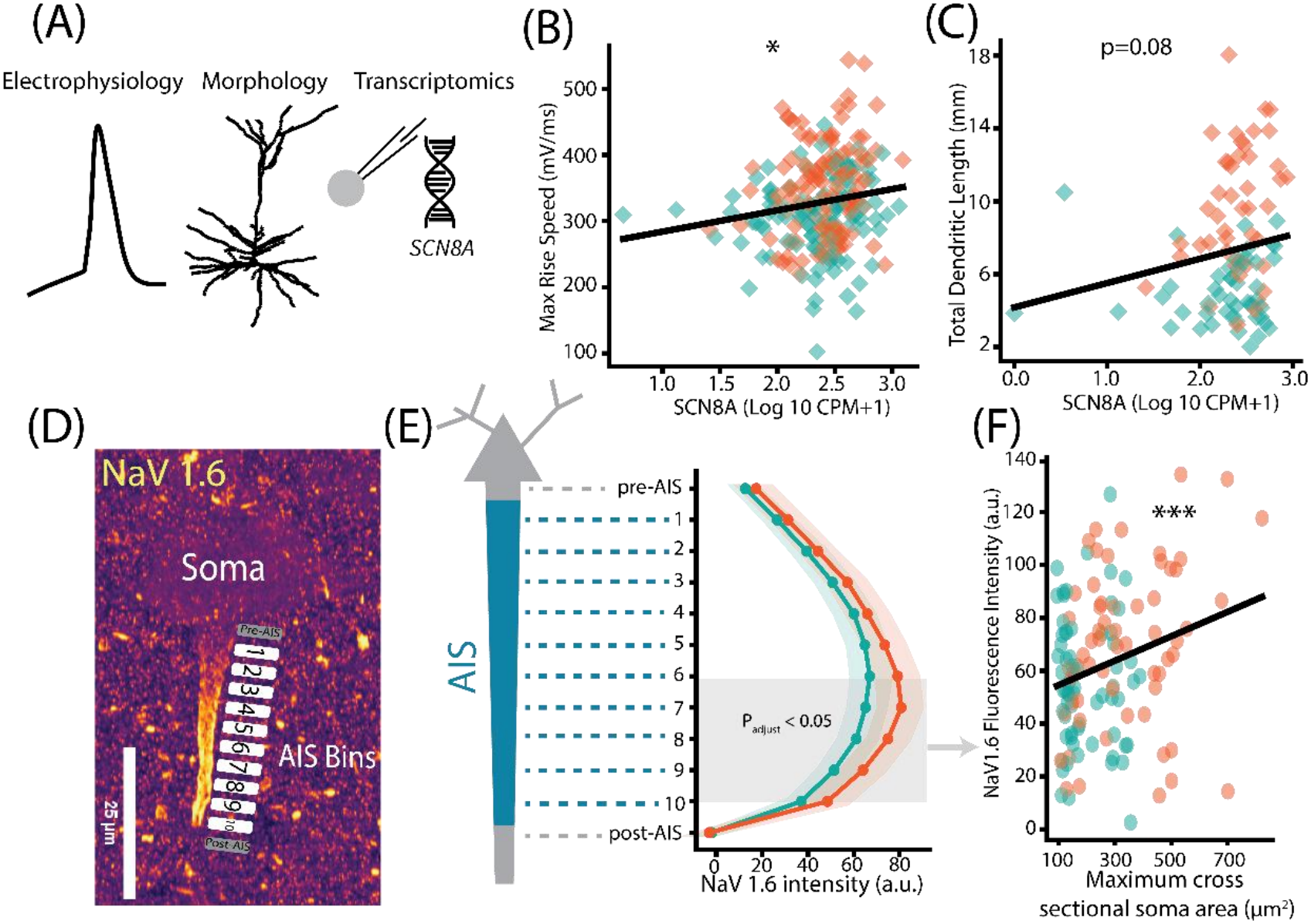
Increased NaV1.6 immunofluorescence intensity at the distal end of large L3 pyramidal neurons. **(A)** Schematic overview of triple modality data acquired by Patch-Seq experiments. **(B)** SCN8A expression levels positively correlated with maximum AP rise speed (LMER: β=29.20, p=0.01). **(C)** SCN8A expression levels trends with total dendritic length (LMER: β=1.36, p=0.08). **(D)** Example of an NaV1.6-immunofluorescently stained AIS (collapsed z-stack image), subdivided into 10 bins to quantify the longitudinal distribution of NaV1.6 expression. **(E)** Analysis revealed higher NaV1.6 immunofluorescence in distal half of the AIS in layer 3 compared to L2 PNs (LMER: β=8.42, p<0.001; Benjamini-Hochberg false discovery rate (FDR) corrected p< 0.05). **(F)** Soma area positively correlated with distal AIS (maximal) immunofluorescence intensity of NaV1.6 (LMER: β=0.058, p<0.001).

To compare Nav1.6 immunofluorescence intensity between L2 and L3 neurons, and within longitudinal axis of the AIS, the AIS was divided into 10 longitudinal bins (Fig. 4D).

L3 pyramidal neurons also exhibited higher NaV1.6 immunofluorescence intensity in the distal AIS (bins 6–10), but not in the proximal AIS (bins 1–5), compared with L2 neurons (Fig. 4E; LMER: β = 8.42, p < 0.001; Benjamini–Hochberg false discovery rate (FDR)-adjusted p < 0.05). These findings indicate that distal NaV1.6 enrichment is more pronounced in L3 pyramidal neurons. We next examined whether NaV1.6 expression scales with cell size by assessing the relationship between fluorescence intensity and somatic area. NaV1.6 immunofluorescence intensity average in the distal AIS correlated significantly with soma size in human L2/L3 pyramidal neurons (Fig. 4F; LMER: β=0.058, p<0.001). Large L3 pyramidal neurons exhibit increased NaV1.6 levels, with particularly pronounced enrichment in the distal AIS, where these channels contribute to AP initiation (*27*) .

### Long and wide AIS support fast AP kinetics in large L3 neurons

Electrophysiological and morphological analyses suggest an association between AIS geometry and fast AP onset kinetics. To investigate the impact of length, diameter, and channel density distributions on AP onset kinetics, we used a conductance-based computational modeling approach of realistic human morphologies varying in size and complexity (Fig. 5A, Fig. S2) (*5*). The models of three distinct pyramidal neuron morphologies, differing markedly in total dendritic length (Fig. 5A), were equipped with biophysically realistic human voltage-gated sodium and potassium channel conductances fitted to physiological measurements from human pyramidal neurons (*18*). Sodium, potassium and Ih (HCN-channels) conductance were added to soma, axon and dendrites (Table S2). In addition, a low-threshold sodium channel (Table S2: NaAx) was added to the axonal (AIS) structure to mimic NaV1.6 function. Using the BluePyOpt evolutionary routine, each morphology was optimized to match the electrophysiologically recorded membrane potential traces of these very same neurons for both intrinsic excitability (short-pulse 3 ms) and corresponding AP waveform (*33*) (Fig. S2, Fig. S3, Table S1, Table S2). To test the impact of AIS length on AP kinetics, AIS lengths were systematically altered whilst keeping diameters and channel densities unchanged. To get a complete picture, the full spread of the experimentally observed parameter ranges (see Fig. 3C) was investigated. As in the electrophysiological analysis for Figures 1 and 2, we analyzed AP rise speed and onset rapidity, in addition we investigated spike timing as a control for neuronal excitability (defined as the time delay between stimulation onset and AP peak; Fig. 5B, Fig. 5C). To maintain a realistic relationship between AIS geometry and VGSC density, we fitted a logistic function to the NaV1.6 fluorescence intensity data (Fig. 4E) and scaled the low-threshold-activated sodium channel densities in our modeled AIS accordingly (Fig. 5A-II). Densities of our regular sodium channel were inversed to the NaAx, in accordance with Tian *et al* (2014).

**Figure 5.**
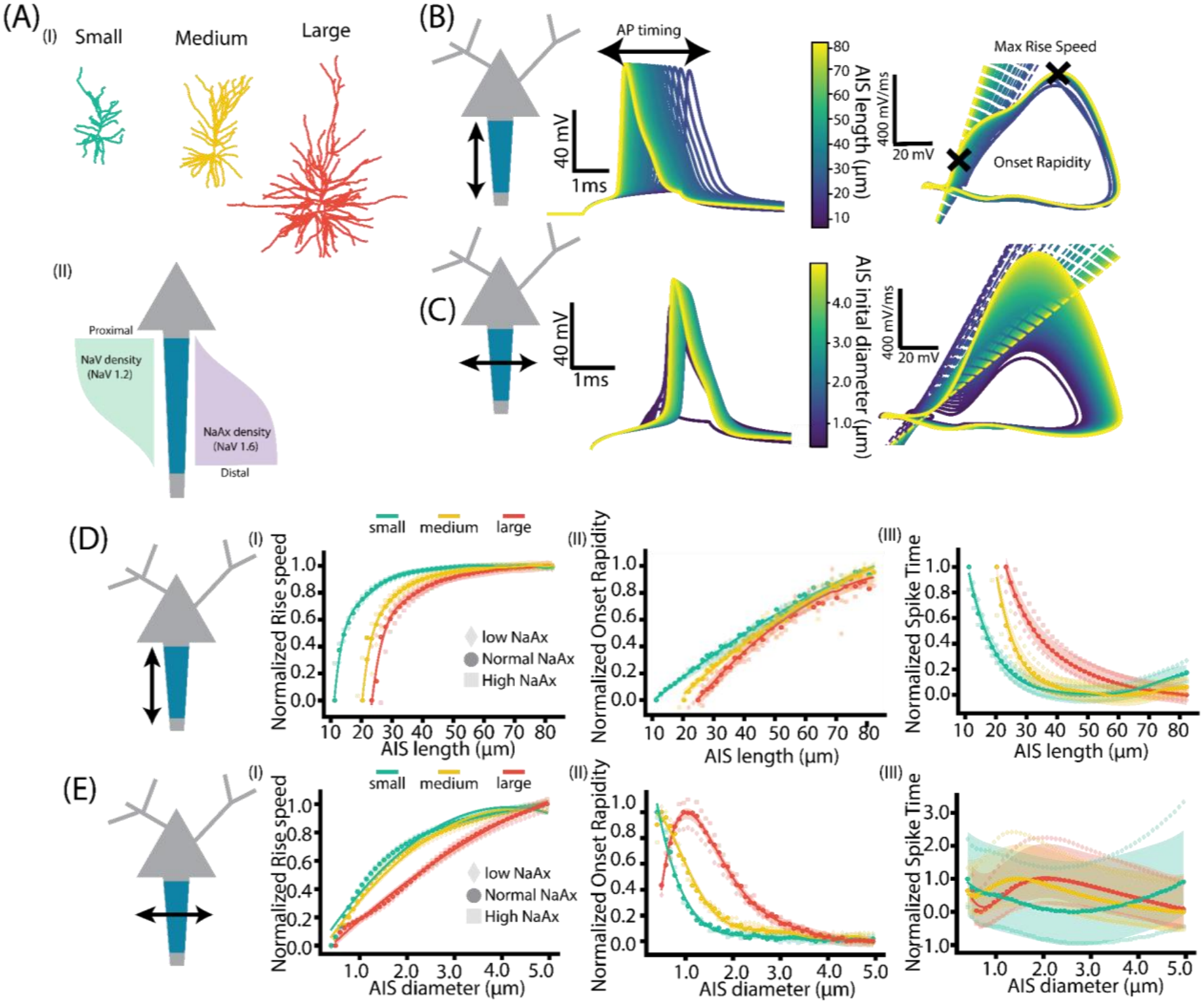
Large Human L2/3 pyramidal neurons require long and wide AIS for fast AP onset kinetics. (A). (I) Example of morphological reconstructions used for computational modeling (II) distribution pattern of voltage-gated Na+ channels along the AIS. Mirroring expression patterns of the normal and low-voltage threshold activated channel (NaAx) were used. **(B)** Example action potentials (left) and AP phase planes (right) with varying AIS lengths for the large morphology model. Traces indicate empirically obseverd range of APs tested for 50 different lengths. **(C)** Example action potentials (left) and AP phase planes (right) with varying AIS diameters for the large morphology model. Traces indicate empirically obseverd range of APs tested for 50 different diameters. **(D)** Effects of variable AIS length on AP properties show a right shift of curves transitioning from small (turquoise), medium (yellow) to large (red) morphology models for rise speed (I), onset rapidity (II) and AP timing (III). Circles indicate parameter estimation at nominal (100%) NaAx conductance, diamonds indicate low (79% distal NaAx ) conductance and squares indicate (121% distal NaAx). Fit indicates polynomial fit for 100% distal NaAx. Shaded area indicates average deviation from nominal NaAx conductance. **(E)** Effects of varying AIS diameter on AP properties show a right shift of curves transitioning from small (turquoise), medium (yellow) to large (red) morphology models for rise speed (I) and onset rapidity (II). (III) For the small morphology model (turquoise) an inverted U shape pattern was established. For the medium (yellow) and large (red) morphologies this pattern was preceded by a fast timing in the small morphology domain. Circles indicate parameter estimation at nominal (100%) NaAx conductance, diamonds indicate low (79% distal NaAx) conductance and squares indicate (121% distal NaAx). Fit indicates polynomial fit for 100% distal NaAx. Shaded area indicates average deviation from nominal NaAx conductance

Figure 5B shows examples of the effect of AIS length manipulation on AP shape and onset kinetics in the large neuron model: a longer AIS facilitated fast AP shape and rapid onset kinetics. Across all three models, increasing AIS length increased the maximum AP rise speed, plateauing in the more distal half of the experimentally observed parameter space of AIS length (Fig. 5D-I). The AIS length–AP rise speed relationship shifted progressively to the right as model cell size increased. In addition to the optimized channel conductance (circles), we tested the effect of altered NaAx conductance to reflect differences in distal AIS NaV1.6 levels (Fig. 4E). We therefore modelled two additional conditions: reduced distal NaAx conductance (79%; diamonds) and increased distal NaAx conductance (121%; squares), both relative to the proximal AIS (Fig. 5D). For AP rise speed the altered distal NaAx conductance shifts the curves to the right for high conductance (similar length results in increased rise speed) and to the left for the low conductance. Notably, the difference between low and high distal NaAx conductance seemed the biggest for the large cell morphology model. Consistent with AP rise speed, increasing AIS lengths resulted in faster AP onset rapidity with a clear right shift for the larger morphologies (Fig. 5D-II). Similar to rise speed, minimal shifts in curves were observed when changing NaAx conductance to high (121%) and low (79%) densities in the distal part of the AIS.

Next, we simulated the effects of AIS structural properties on spike timing. When systematically changing AIS lengths, U-shaped patterns were observed, longer AIS improved spike timing to shorter delays for the initial part of the AIS length parameter space (Fig. 5D-III). However, for the small- and medium-morphology models, exceeding 50-60 µm resulted in longer spike time delays. For the large cell morphology model, we observed a rightward shift in the curve where the plateau of improved spike timing was only reached at the very end of the observed AIS lengths (+ 80µm). NaV conductance also had the greatest relative influence on spike timing, compared to rise speed and onset rapidity, as indicated by the shaded area around the fitted curve. As with AP rise speed and onset rapidity, this influence appeared most pronounced in the large-cell morphology model. These results suggest that large neuronal morphologies benefit most from AIS elongation in terms of AP onset kinetics and spike timing.

Next, we examined the effect of AIS diameter on AP onset kinetics and spike timing (Fig. 5C, Fig. 5E). As observed for the AIS length, increasing AIS diameter boosted AP rise speed with the effect becoming more pronounced as neuronal morphology increased in size (Fig. 5E-I). However, unlike AIS length, increasing AIS diameter slowed down AP onset rapidity in the small and medium sized pyramidal neuron models (Fig. 5E-II). Only in the large pyramidal neuron morphology model did AP onset rapidity increase with AIS diameter, reaching an optimum at diameter 0.99–1.17 µm diameters, before declining at wider diameters (Fig. 5E-II).

The effects of AIS diameter on AP timing differed across neuronal morphologies. In the small pyramidal neuron model, increasing AIS diameter progressively shortened spike delays up to a turning point at 2.53–2.71 µm, beyond which spike timing became slower again (Fig. 5E-III).

Medium and large morphology cell models showed a different relationship between diameter and AP timing.

At smaller diameters, spike timing was relatively fast but progressively slowed as diameter increased. However, this trend reversed beyond a turning point (1.35–1.53 µm in the medium-sized model and 1.94–2.18 µm in the large-sized model), with further increases in AIS diameter improving spike timing. These findings suggest that narrower diameters in the medium- and large pyramidal neuron morphology models enhance resistive coupling between the AIS and the soma (*34*) , leading to a fast AP timing (Fig. 5E-III). However, APs initiated at narrower AIS diameters showed slower onset kinetics resulting in a less rapid AP waveform (Fig. 5C). This suggests that although enhanced resistive coupling shortens the stimulus-to-spike delay, it may compromise other aspects of neuronal processing. Especially large L3 pyramidal neurons benefit from wide AIS diameters that support fast AP onset kinetics. Similar to AIS length, changes in distal NaAx conductance had only minor effects on AP rise speed and onset rapidity (Fig. 5E-I, Fig. 5E-II). However, conductance changes had a much more pronounced effect on spike timing, with extreme increases in AIS diameter producing two- to threefold changes in spike latency. The overall relationship between AIS diameter and spike timing remained consistent across all neuronal morphology models.

### Wider AISs support fast AP initiation in large L2/3 pyramidal neurons

Thus far, we have shown that AIS length and diameter independently regulate AP properties. However, during pyramidal neuron development, these structural parameters likely scale together with increasing neuronal size. To investigate how AIS length, diameter and tapering along the proximo-distal axis interact to shape AP properties, we investigated 2500 diameter-length combinations spanning the full experimentally observed AIS parameter range shown in *Figure 3* (Fig. 6A). To assess how morphological diversity influences AP onset properties under realistic conditions, the experimentally determined parameter space was translated into geometry ranges for three neuronal morphology models: small (L2 cells, 5th–95th percentile, correcting for severe outliers), medium (L2/3 cells, overall 5th–95th percentile), and large (L3 cells, 5th–95th percentile) (highlighted regions; Fig. 6B). First, concerning the AP rise speed (Fig. 6B; left), we observed a pattern similar to that in Fig. 5: increases in AIS dimensions generally resulted in faster AP rise speeds. In addition to a clear rightward shift in parameter space, the larger morphology models appeared to show a stronger dependence on AIS diameter (Fig. 6C). This was reflected by increasingly vertical isometric percentile lines, indicating a greater contribution of AIS diameter to AP rise speed. Similarly, the parameter space shifted rightward in the large-cell morphology model, indicating that larger AIS diameters are required to enhance onset-rapidity specifically in large neurons (Fig. 6B; center). Increasing AIS diameter appears to enhance onset rapidity primarily in larger neurons, whereas in

**Figure 6.**
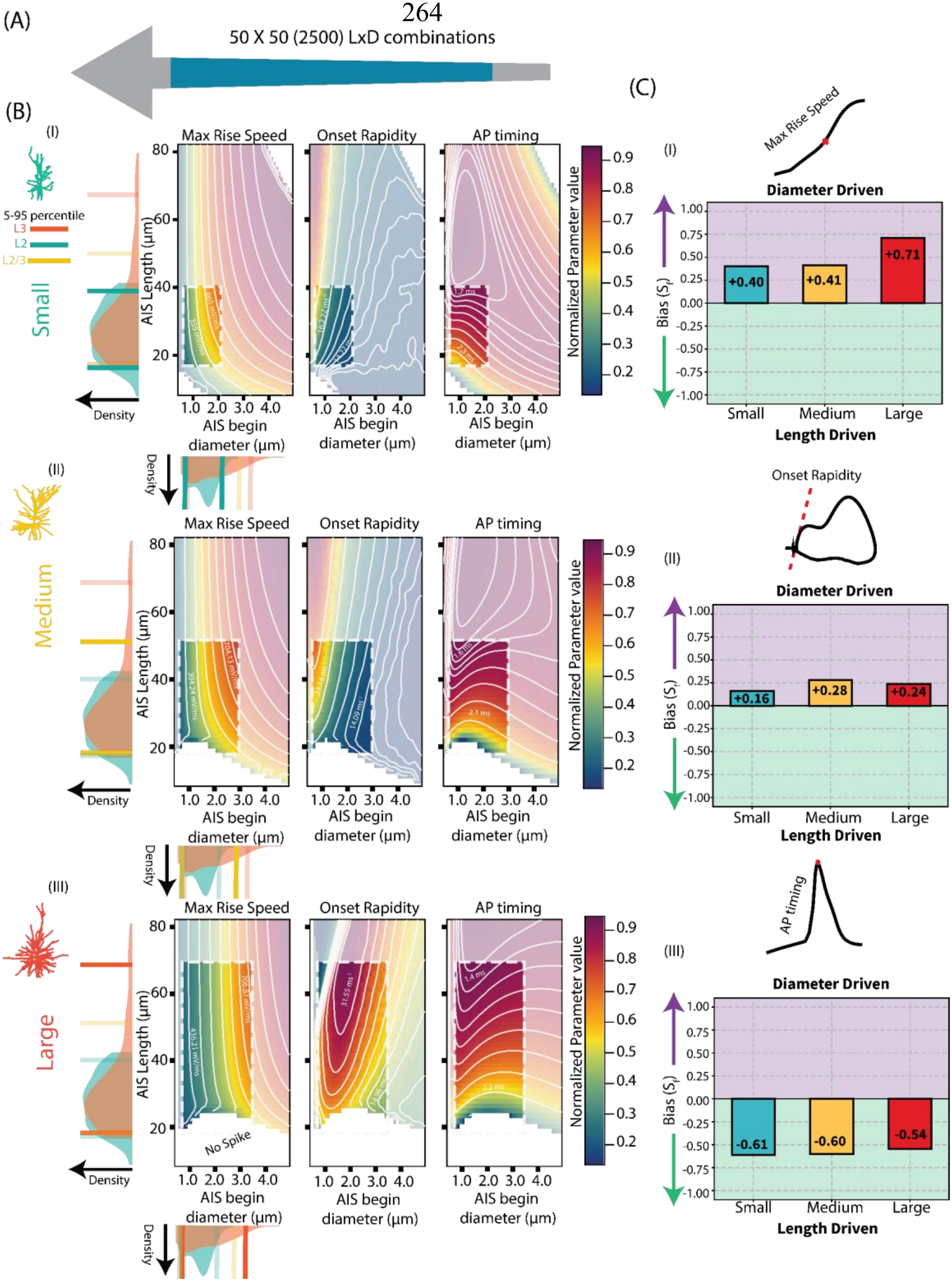
Increased AIS diameter benefits AP onset kinetics in large L2/3 morphologies. **(A)** Scenario of simulating 50x50 (2500) combinations of AIS length (y-axis) and diameters (x-axis) **(B)** Parameter space exploration for rise speed, onset rapidity and AP timing. (I): small morphology model; (II) medium morphology model; (III) large morphology model. Color maps indicate normalized (within a single morphology model) parameter values. Isometric lines indicate percentile boundaries in 10% increments. Observed empirical ranges for lengths and diameters are indicated with adjacent colored bars (orange:L3, turquoise:L2, total distribution (L2/3): yellow. White areas indicate AP failure. Kernel density estimation (KDE) of length and diameter distributions, for each layer, are displayed along the axes. Insets in each plot indicate 5-95 percentile of the physiological ranges of morphological parameters (established in Fig 3.). **(C)** Local sensitivity gradients calculation for the parameters rise speed, onset rapidity and spike timing indicated as morphological sensitivity index (S_f_). (I) Morphological sensitivity index for parameter rise speed reveals strong diameter dependence in the large morphology model. (II) Morphological sensitivity index for parameter onset rapidity reveals moderate diameter dependence in all morphologies.(III) Morphological sensitivity index for parameter spike timing reveals strong length dependence in all morphology models.

Finally, we examined AP timing. As dendritic volume and soma size increased, the high-percentile isometric regions shifted towards longer and wider AIS configurations (Fig. 6B; right). AP timing appeared to be more sensitive to changes in AIS length than diameter, as indicated by the predominantly horizontal isometric lines. In the large-neuron morphology cell model, the isometric lines exhibited a dip at narrow AIS diameters, indicating shorter spike delays at the narrow diameters (Fig. 6B-III). This may reflect enhanced resistive coupling between the AIS and soma in larger neuronal morphologies.

To rule out potential effects of optimized parameter sets, we tested all possible combinations of parameter sets and neuronal morphologies (Fig. S5). Across these combinations, we found that parameter-set selection shifted the sensitivity of each morphology to AIS diameter and length but did not alter the overall curvature of the relationships or reverse any of the previously observed morphology-dependent effects. Furthermore, to control for effects of changing channel density, we ran our parameter space exploration with a constant total VGC conductance in the AIS (Fig. S6). Within the experimentally observed AIS diameter range, maintaining constant NaV conductance resulted in a failure to generate APs in the larger morphology neurons, indicating that changes in AIS geometry alone are insufficient to sustain AP generation in larger neuronal morphologies, and supporting the likelihood that NaV channel number increases alongside AIS membrane area.

To distinguish between the contributions of AIS length and diameter to AP rise speed, onset rapidity and spike timing, we calculated local sensitivity gradients (S_f_) for each parameter (*35*). To determine whether physiological outputs were predominantly sensitive to axon initial segment diameter (*D*) than length (*L*), we calculated local spatial gradients across the normalized parameter space (see Methods). Sensitivity index (S_f_) revealed the relative contribution of the AIS diameter to AP rise speed (Fig. 6C-I). This sensitivity was similar in the small and medium morphology models (small:0.40, medium:0.41), but substantially larger in the large morphology model (0.71). Similarly, AP onset rapidity was also predominantly influenced by AIS diameter. In this case no clear differences were observed among the three morphology models (small:0.16, medium:0.28, large:0.24). In contrast to AP rise speed and onset rapidity, AP timing showed a strong dependence on AIS length. The small morphology neuron exhibited the greatest sensitivity (−0.61) followed by medium (−0.60) and large (−0.54) models. Together, these findings suggest that larger L2/3 pyramidal neurons rely more strongly on AIS diameter to achieve sharp AP onset kinetics.

### Proximal axon diameter predicts AP onset kinetics in large pyramidal neurons

Our computational modeling results predicted axon diameter to be a major determinant of fast AP onset and sharp AP waveform, especially in large human L2/3 pyramidal neurons. To test whether these predictions hold true for large L3 pyramidal neurons, we reconstructed the proximal part of the axon segment (aspiny neurite) from a subset of electrophysiologically recorded, biocytin-labeled neurons in Fig 1 and Fig 2 (Fig. 7A). Proximal axon diameter was measured 2 µm from the soma, the end of the taper was measured at 30 µm from the soma, based on experimentally determined AIS onset and AIS termination positions (Fig. 7B, Fig. S4). AP onset kinetics in the same neurons were measured from the first AP elicited by a 3 ms rheobase current injection, as described for *Figures 1* and *2*. First, we tested whether larger initial axon diameters were present in (electrically-determined) large neurons. Linear mixed-effect models revealed a positive relationship between measured initial axon diameter and whole-cell capacitance (LMER: β=42.82, p=0.002), indicating that large neurons indeed have wider proximal axon diameter (Fig. 7C-I). Similar to the initial axon diameter, the diameter measured at the end of the taper also showed a positive relationship with cell capacitance (Fig. 7D*-I*, LMER: β=44.60, p=0.016) indicating that electrically large human L2/3 pyramidal neurons have wider AIS. In addition, our modeling predicted the AIS diameter is a primary structural determinant of fast AP rise speed, assuming that NaV channel density within the AIS remains constant (Fig. 6C). In the neurons we recorded these parameters from, we indeed found a positive relationship between AP rise speed and initial AIS diameter (Fig. 7C-II, LMER: β=119.53, p=0.004) but not terminal axon diameter (Fig. 7D-II, LMER: β=6.85, p=0.920). These findings support the model’s prediction that proximal AIS diameter is a major determinant of AP rise speed. In addition, our models predicted that AP onset rapidity is moderately dependent on AIS diameter. Consistent with the results for AP rise speed, our recordings showed a positive relationship of AP onset rapidity and initial axon diameter (Fig. 7C-III, LMER: β=7.68, p=0.05) but not terminal axon diameter (Fig. 7D-III, LMER: β=0.21, p=0.97). Finally, our computational results indicated that AP timing depends more strongly on AIS length than diameter. In agreement with this prediction, neither initial axon diameter (Fig. 7C-IV, LMER: β=-0.30, p=0.06) nor terminal axon diameter (Fig. 7D-IV, β=-0.045, p=0.49) showed a relationship with AP timing. To offset the electrical cost associated with larger AIS diameter, L3 neurons may compensate by increasing distance between the soma and AIS (Fig S4A), thereby electrically isolating the AIS. Consistent with this possibility, the soma-to-AIS onset distance was significantly greater in L3 neurons (Fig. S4B-II; Mann-Whitney-U-test: U=1198.5, p < 0.01). Together, these results support our computational predictions that a large proximal AIS diameter accelerates somatic AP onset kinetics

**Figure 7.**
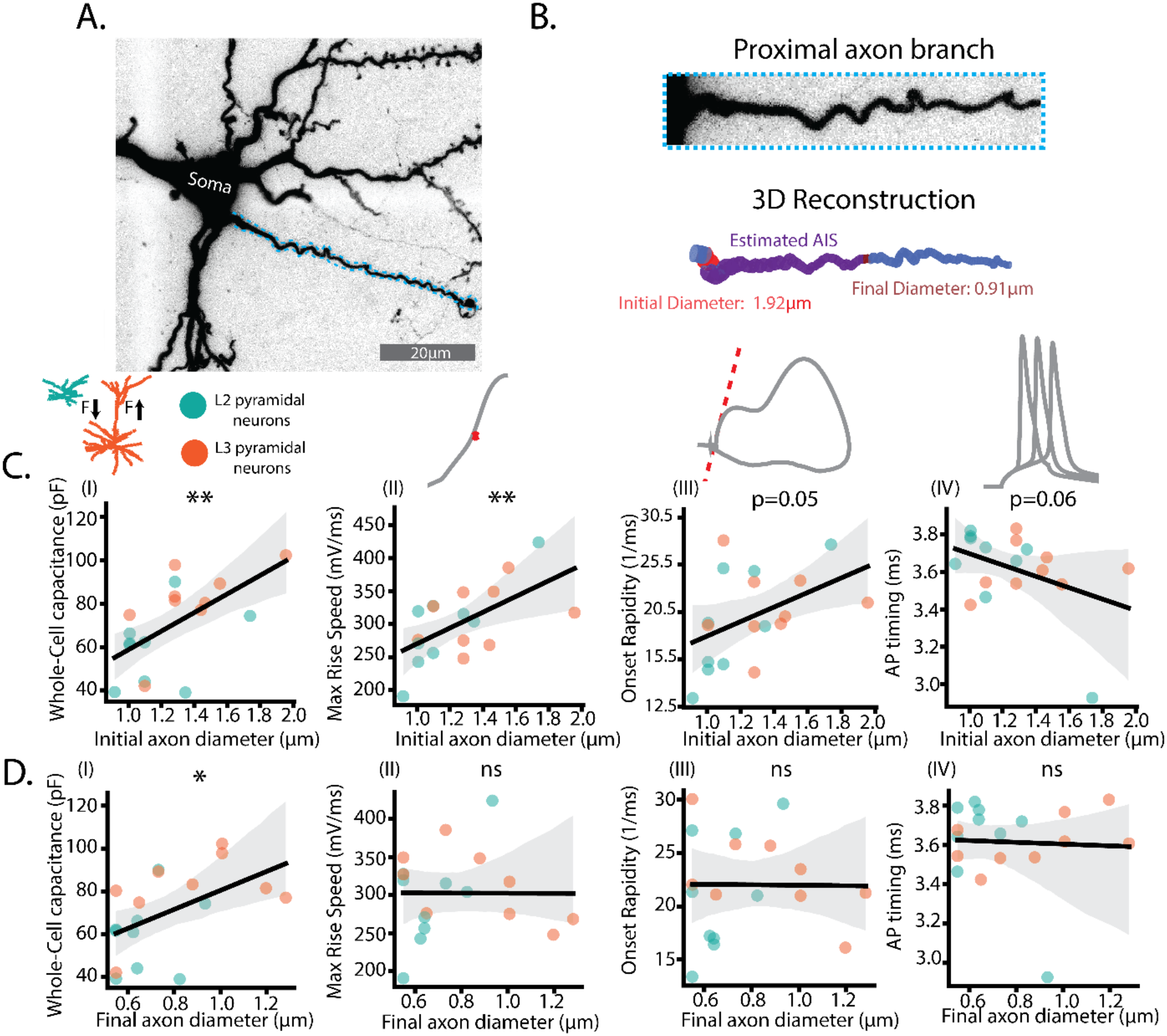
Proximal, not distal, axon diameter relates to fast AP onset kinetics in human L2/3 pyramidal neurons. (A) Max projected 63x confocal image of streptavidin-Alexa-488 biocytin labeling. Cyan dotted lines indicate axonal branch (aspiny). **(B)** Upper: zoomed in section used for reconstruction of the proximal axon branch (aspiny) of a human L2/3 pyramidal neuron. Lower: example 3D reconstruction of the proximal axon; morphological measurements are taken at the start (red; 2.48 µm from soma) to the end (brown; 30 µm from soma). Initial diameter and final diameter are extracted from each axonal reconstruction. **(C)** Relationships between initial axon diameter and capacitance (I; LMER: β=42.82, p=0.002 ), AP rise speed (II; LMER: β=119.53, p=0.004), onset rapidity (III; LMER: β=7.68, p=0.05) and AP timing (IV; LMER: β=-0.30, p=0.06) **(D)** Relationships between final axon diameter and capacitance (I; LMER: β=44.60, p=0.016 ), AP rise speed (II; LMER: β=6.85, p=0.92), onset rapidity (III; LMER: β=0.21, p=0.97) and AP timing (IV; LMER: β:-0.045, p=0.49) For all : L2 N=9, L3 N=9; *** P<0.001 ** P<0.01 * P<0.05

## Discussion

In this study, we investigated whether the structural and functional properties of the axon initial segment (AIS) account for the rapid action potential (AP) onset kinetics observed in large layer 2/3 pyramidal neurons of the adult human cortex. We demonstrate that AIS geometry scales with neuronal size and contributes to faster AP onset kinetics in large human supragranular pyramidal neurons. Both physical and electrical measures of neuron size were positively associated with AP onset kinetics, implicating AIS morphology as a key determinant of AP initiation. Structural analyses and computational modeling predicted that a wider AIS promotes faster AP waveforms, particularly in large supragranular pyramidal neurons, whereas AP timing (stimulus-to-spike latency) depends predominantly on AIS length. Experimental recordings supported these predictions, revealing that wide proximal axon diameter is positively associated with rapid AP onset kinetics and precise AP timing in large human L2/3 pyramidal neurons.

Rapid AP waveforms have been linked to enhanced cognitive processing (*4*, *14*, *19*, *36*), highlighting the functional importance of fast AP onset kinetics. Previous studies have associated AIS position and length with dynamic tuning of neuronal excitability (*21*, *24*, *27*, *34*, *37*, *38*). Although adjustments in excitability can enhance signal processing by modifying neuronal responses to incoming input, as demonstrated in sensory systems (*23*, *39*), recent evidence indicates that increased current density at the AIS can also actively shape the AP waveform, thereby increasing neuronal encoding precision (*25*). Furthermore, the position of the AIS relative to the soma influences both AP waveform and input-output transfer functions in pyramidal neurons (*40*). Beyond ensuring millisecond-level precision in neuronal output, rapid spike onset in somato-dendritic compartments is critical for dendritic signal integration, coincidence detection, and spike-timing-dependent plasticity (*41*, *42*). Here, we identify a structural specialization of the AIS that may support efficient high-frequency signal processing in large human supragranular neurons.

Human L2/3 pyramidal neurons show greater diversity and morphological complexity (*5*, *7*) than their counterparts in other species (*3*), suggesting that distinct functional and structural adaptations may have evolved to support rapid input-output transformations. Human-specific functional adaptations of the AIS have been reported in both pyramidal neurons (*43*) and interneurons (*28*). In our study, immunofluorescence measurement and RNA-expression levels of the low-threshold activated channel NaV1.6 suggested a potential increase in sodium conductance in the AIS of large human pyramidal neurons (see also Tian et al., 2014). However, within the range of fluorescence intensity observed experimentally, our modeling predicted that variations in the NaV1.6 density have only modest influence on AP onset kinetics. Instead, these modest changes in NaV1.6 conductance, like changes in AIS length, appear to influence stimulus-to-spike delay more strongly.

In contrast to modulation through ion channel densities, our results indicate that AIS macro-architecture is the major determinant of AP waveform. Interestingly, comparisons of AIS architecture across cortical cell types in mice have highlighted differences in length rather than diameter (*44*). However, consistent with our findings, enlarged AIS diameters have been identified as a key structural determinant of fast AP initiation in retinal ganglion cells (*26*). Furthermore, a study of GABAergic innervation of the AIS quantified AIS size in PNs throughout the cortical layers and found that, in human cortex, the largest AISs belong to L3 pyramidal neurons, whereas in mouse cortex the largest AISs are found in L5 (*45*) . Although genetic adaptations specifically linked to AIS diameter have not yet been described in human neurons, conditional knock-out of the transcription factor COUP-TFI in mice selectively altered AIS diameter development and impaired AP generation (*46*). Similar evolutionary mechanisms may have accompanied human cortical expansion, favoring the maintenance of a sufficiently wide AIS diameter to support AP onset kinetics countering the substantial somato-dendritic electrical load of L3 pyramidal neurons.

Although wider proximal axons facilitate rapid AP onset, they also impose a greater metabolic burden and increase the somatic current sink effect, potentially reducing intrinsic excitability (*47*, *48*). Despite this increased potential metabolic cost, our results indicate that AP rise speed in larger neurons is primarily governed by AIS diameter. The interplay between the substantial somato-dendritic current sink and resistive coupling between the AP initiation site and the soma may help explaining why neurons of different sizes respond differently to changes in AIS geometry. Lengthening the AIS increases axial resistance (R_a_) in approximate proportion to the distance between the initiation site (x) and the soma, whereas increasing AIS diameter (d) reduces R_a_ quadratically (*26*, *34*).

Increasing AIS length and narrowing diameter both increase electrical isolation of the AP initiation site from the soma, providing an energy-efficient mechanism for spike generation. However, our result show that, in larger neuronal morphologies, electrical isolation through reduced AIS diameter substantially slows the AP waveform kinetics. This suggests that large neurons favor enhanced axial conductance, compromising electrical isolation, to maintain rapid AP onset (*34*). This is in line with and complementary to, previous work showing that low R_a_ between the AIS and the large somato-dendritic current sink in human neurons robustly clamps the AIS voltage, thereby promoting sharp spike initiation (*19*). Although AIS position is dynamically regulated rather than fixed (*21*, *49*), our results suggest that large L3 pyramidal neurons may fine-tune electrical isolation by relocating the AIS distally without compromising AIS diameter.

Alternatively, wider and longer AIS may provide additional NaV current required for sufficient depolarization of the somato-dendritic membrane. In our simulations we explored two scenarios: one in which the total number of voltage-gated channels (VGCs) scaled linearly with membrane surface area, thereby maintaining constant channel density; and another in which total conductance was held constant, requiring channel density to decrease as membrane area increased. Therefore, we cannot fully disentangle the geometrical effects (lower R_a_) from those of the additional NaV current evoked by greater number of channels. However, when we increased axonal membrane area whilst keeping total NaV conductance unchanged, AP generation failed within the geometrical range observed in our morphological analyses for the larger L3 PNs. The additional membrane area increases the axonal capacitive load and consequently the depolarizing current required for AP initiation, making a scenario with constant total NaV conductance less physiologically plausible. Nevertheless, the diameter dependent effect on AP rise speed and onset rapidity was preserved in both simulation conditions. Thus, improved axial current transfer, increased depolarizing current, or a combination of both may be required to support sufficiently rapid AP generation in larger neurons. In addition to NaV1.6 conductance studied here, other VGCs, such as K^+^, Ca^2+^ and other Na^+^ channel subtypes may also influence AP initiation at the AIS, as demonstrated in rodents (*37*) and human neurons (*28*). Although investigating their contributions was beyond the scope of this study, these channels may substantially shape AP generation.

Finally, we established that AIS dimensions scale allometrically with neuronal size across the heterogeneous population of human supragranular pyramidal neurons in the neocortex. These structural adaptations, which support fast AP generation, provide further evidence that large L2/3 neurons constitute a specialized subpopulation of high-fidelity information processing units (*4*, *17*, *50*) . Beyond their enhanced computational capacity, large human L3 pyramidal neurons have also been reported to display selective vulnerability in neurodegenerative and cognitive disorders (*8–10*). Understanding these fundamental structural-functional adaptations in human cortical neurons may therefore provide important insights both into human cognitive specialization and disease susceptibility.

## Author contributions

Conceptualization: S.L.W.D, N.A.G, and H.D.M. Methodology: S.L.W.D, A.T. and E.B. Investigation: S.L.W.D, A.T, E.B., H.A.M and B.E.M. Formal analysis: S.L.W.D, A.T, H.D.M, N.A.G. and K.L. Computational modeling S.L.W.D Writing—original draft: S.L.W.D and A.T. Writing—review and editing: S.L.W.D, A.T, K.L. , N.A.G., H.D.M. Resources: S.I., N.V, D.P.N, G.H, H.K, B.K., K.L., N.A.G., H.D.M. Supervision: H.D.M, K.L and N.A.G. Funding acquisition: N.A.G, H.D.M and K.L.

## Acknowledgements

This project has received granting from European Research Council advanced grant “Fasthumanneuron” number 101093198 (H.D.M.); the NWO Gravitation program BRAINSCAPES: A Roadmap from Neurogenetics to Neurobiology (NWO: grant number 024.004.012) (H.D.M.); from the European Research Council (ERC) under the European Union’s Horizon Europe research and innovation programme ERC consolidator grant “HumanCircuits” number 101229280 (N.A.G.); Dutch Research Council (NWO) under NWO-Talentprogramma 2021 VIDI grant number VI.Vidi.213.014 (N.A.G.); Project no. TKP-2021-EGA-05 has been implemented with the support provided by the Ministry of Science and Technology of Hungary from the National Research, Development and innovation Fund, financed under the TKP2021-EG funding scheme (K.L). Project no. 2022-2.1.1-NL-2022-00005 was implemented with support provided by the Nemzeti Kutatási, Fejlesztési és Innovaciós Alap (https://nkfih.gov.hu) financed under the 2022-2.1.1-NL funding scheme (K.L.). The project has received funding from the EU’s Horizon 2020 research and innovation program under grant agreement No. 739593 (K.L.); Magyar Tudományos Akadémia OTKA K_134279 (K.L.) and ADVANCED_150382 (K.L.), The Hungarian Scientific Research Fund (https://nkfih.gov.hu) grant number ANN-135291 (K.L.).

## Materials and Methods

### Human tissue samples

All procedures related to human patient material were approved by the Medical Ethical Committee of the Vrije Universiteit Amsterdam (2014.297 - NL49485.029.14 - A2014.297.0004), the Scientific and Research Ethics Committee (ETT TUKEB, Hungary, license number BM/25042-1/2024), and the University of Aachen (Approval (EK-067/20)) and were conducted in accordance with the Declaration of Helsinki. Informed consent was obtained from all patients included. Cortical brain samples were collected from 19 patients (Electrophysiology: 5 male, 6 female, 2 unknown; age (years) mean ± SD, 52.8, 20.78; Immunohistochemistry: 5 male, 1 female; age (years) mean ± SD, 53.38, 20.00) to gain access to a deeper-lying structural pathology (Electrophysiology: 8 tumor resection, 5 epilepsy; hemisphere: 9 right, 2 left, 2 unknown; lobe: 10 temporal, 2 frontal, 1 occipital; Immunohistochemistry: hemisphere: 3 right, 3 left). Data from 11 patients was collected at the Amsterdam University Medical Center, 1 from Utrecht University Medical center, 1 from Aachen University Medical Center and 6 from University of Debrecen Clinical Centre, Hungary.

### Tissue processing for acute slice preparation

Upon removal, cortical tissue was placed into carbogen-saturated N-Methyl-d-glucamine (NMDG) solution (93 mM NMDG, 2.5 mM KCl, 1.2 mM NaH2PO4, 30 mM NaHCO3, 20 mM Hepes, 25 mM d-glucose, 5 mM Na-ascorbate, 3 mM Na-pyruvate, 10 mM MgSO4, and 0.5 mM CaCl2. pH was adjusted to 7.3 before addition of MgSO4 and CaCl2 with ∼10 to 15 ml of 5 M HCl). Prior to slicing, pia was removed from the cortical surface. Using a vibratome (Leica, 1200Vs) 350 µm-thick slices were made perpendicular to the cortical surface. Slices were incubated for 12 min at 34 °Cin NMDG solution. After, slices were transferred to holding solutions (92 mM NaCl, 2.5 mM KCl, 1.2 mM NaH2PO4, 30 mM NaHCO3, 20 mM HEPES, 25 mM d-glucose, 5 mM Na-ascorbate, 3 mM Na-pyruvate, 2 mM thiourea, 2 mM MgSO4, and 2 mM CaCl2. pH was adjusted to 7.3 before addition of MgSO4 and CaCl2 to 7.3 with 1 M NaOH).

### Electrophysiological measurements

Slices were placed in a perfusion chamber continuously perfused with oxygenated (95% O_2_, 5% CO_2_) ACSF (in mM: NaCl 126.00, KCl 2.50, NaH_2_PO_4_*H_2_O 1.25, MgSO_4_*7H_2_O 1.00, CaCl_2_ * 2H_2_O 2.00, D-Glucose 12.50, NaHCO_3_ 26.00, Kynurenic Acid 1.00, Picrotoxin 0.10 ) at 34 °C. Neurons were visualized with a 40x water immersion objective (Olympus PlanFluo 40X, NA:0.8) mounted on an Olympus BX51WI microscope equipped with DIC. Healthy appearing neurons were selected in L2/3 (250 – 1200 µm from pia). Borosilicate glass electrodes, pulled to a resistance of 4-6MΩ, were back-filled with intracellular solution (in mM:110 potassium gluconate, 10 HEPES, 0.2 ethylene-glycol-bis (2-aminoethylether)-N,N,N,N-tetraacetic acid, 4 potassium chloride, 0.3 guanosine 5’-triphosphate sodium salt hydrate, 10 phosphocreatine disodium salt 1.0 adenosine 5’-triphosphate magnesium salt substituted with 20µg ml^-1^ glycogen and 0.5 U µL^-1^ RNAse inhibitor (Takara 23131A) and 0.5% biocytin, pH 7.3). Electrodes were placed on a Multiclamp 700B headstage (Molecular Devices) fixed to a micromanipulator (Luigs & Neumann). Electrophysiological signals were digitized at 500kHz (National Instruments USB X Series multifunction DAQ) and recorded using multi-electrode-suite (MIES: https://github.com/AllenInstitute/MIES/), Bessel-filtered at 20kHz. Pyramidal-shaped cell bodies were approached with overpressure (50-100 mbar) and upon visual deformation of the membrane negative pressure was applied to achieve cell-attached configuration. If the resistance of the seal exceeded 1GΩ the membrane was broken to achieve whole-cell configuration. Recordings commenced when, upon visual inspection, access resistance (R_acces_) was below 20MΩ the leak (at -70mV) did not exceed 250pA. To allow for *post-hoc* calculation of R_acces_ and leak a 10mV voltage clamp test-pulse was recorded prior to switching to current clamp. Recordings in current-clamp were fully bridge-balanced. Prior to AP characterization resting membrane potentials were recorded for 10 seconds. The neuron was kept at the recorded membrane potentials throughout the entire recording by injecting a bias current. Bias currents were recorded and monitored throughout the entirety of the recordings. APs were evoked with a scaled 3-ms current injection at rheobase. Before finalizing the recording, clamp-mode was switched back to voltage-clamp and a 10mV test pulse was recorded to check stability of the recording. Data from AIBS were quality-checked as described in (*5*). In-house recorded neurons were excluded from analysis if: R_acces_ exceeded 25MΩ either in the beginning or the end of the recording, R_acces_ changed by more than 100% between the beginning and the end of the recording, the maximum bias-current during the recording exceeded 500pA or the average bias-current exceeded 250pA. Traces showing membrane potentials are not corrected for liquid junction potential. Similar to Berg (2021), prior to rheobase measurements the root mean square noise was calculated to check for patch instability.

### Biocytin visualization of neurons and layer annotation

Post recording cortical slices were fixated in 4% paraformaldehyde for 20-30 minutes. After slices were washed and stored in phosphate-buffered saline (PBS) until biocytin visualization. To visualize morphologies slices were incubated with streptavidin-Alexa-Fluor-488 (ThermoFisher: S11223) 1:500 diluted in blocking buffer (2% Triton-X-100, 0.5% Normal donkey serum in PBS) for 2-24 hours. Slices were washed with PBS containing 1:500 4’,6-diamidino-2-phenylindole (0.5mg/ml) for cortical layer visualization and mounted on slides embedded in Aqua-poly/Mount (PolySciences). DAPI signal allowed for visualization of the L1/L2 border as well as the L3/L4 border. This allowed for confirmation of L2/3 presence. Presence in 0-25% of total L2/3 resulted in L2 labeling, 25-100% resulted in L3 labeling (*1*). Neurons with full morphologies were imaged with single channel confocal image-stacks using a 63x glycerol objective (voxel size: 0.092 *0.092 * 0.5 µm) using a Leica SP5 laser scanning confocal microscope equipped with 8kHz resonance scanner (8x line-averaged). For a subset of imaged neurons somato-dendritic and/or axonal reconstructions were made using the simple neurite tracer (SNT) plugin (*51*) in FIJI (*52*). Reconstructions were saved in the SWC format for further visualization and analysis using Python.

### Analysis of AP characteristics and capacitance

Recorded data were saved in neurodata-without-borders (NWB) format (*53*). Neuronal time series were visualized and analyzed with Python (v3.9.21) using the intrinsic physiology feature extractor (IPFX) package (https://github.com/AllenInstitute/ipfx). Visualizations of voltage-traces were made using Matplotlib (3.9.4), representations of analyzed results were plotted using Seaborn (0.13.2). Max Rise speed was calculated by IPFX (upstroke) as the maximum of the first derivative of the membrane potential (dV/dt). Onset rapidity was calculated using a linear fit to the first derivative of the membrane potential at 40 V/s over the initial 40 µs (*54*) . In a small proportion of onset rapidity analyses, a noise event occurred at unpredictable times during the rise-phase of the AP. Therefore, for all detected APs the point of onset and the corresponding window over the next 20 samples (40 µs) was checked manually for correspondence with the actual onset visualized by the phase plot of the AP. AIBS data was not used for onset-rapidity calculations because the mismatch in sampling frequency (AIBS 50kHz, unprofiled: 500kHz) does not allow for reliable or comparable fits. Membrane capacitance was estimated from the capacitive transient evoked by a 10mV voltage step (first sweep of the breakthrough test-pulse protocol). The transient was integrated directly: starting at the current peak and extending over a fixed 9.5ms window, after subtracting the steady-state current (mean of the last 5% of the window), and the resulting charge was divided by the step amplitude (C = Q/ΔV). Traces were not corrected for series resistance, and capacitance was not compensated online. Values should be considered as apparent whole-cell capacitance under our recording conditions, dominated by the soma and proximal dendrites.

### Immunohistochemical preparation for Axon Initial Segment visualization

Resected tissue blocks were immediately immersed in an ice-cold solution containing (in mM) 130 NaCl, 3.5 KCl, 1 NaH2PO4, 24 NaHCO3, 1 CaCl2, 3 MgSO4, and 10 d-(+)-glucose, which was aerated with 95% O2/5% CO2 in a glass container. The container was kept on ice in an insulated box and transported within 20 min to the electrophysiology laboratory under continuous aeration (95% O2/5% CO2). Slices (350-μm thick) were cut using a vibrating blade microtome (Microm HM 650 V, Thermo Fisher Scientific, Cambridge, UK). Tissue fixation and immunolabeling was performed following the procedure described previously(*28*) . Briefly, after pretreatment of the free-floating sections, the following primary antibodies were used: monoclonal mouse anti-spectrin beta-IV (1:100, Invitrogen, Thermo Fisher Scientific, Waltham, MA, USA), polyclonal rabbit anti-NaV1.6 (SCN8A, 1:300, Alomone Labs, Jerusalem, Israel) and polyclonal goat anti-NeuN (1:1000, Invitrogen, Thermo Fisher Scientific, Waltham, MA, USA). Fluorescence immunolabeling was visualized for confocal microscopy using the following secondary antibodies: DAM Alexa 488–conjugated donkey anti-mouse (1:400, Jackson ImmunoResearch, www.jacksonimmuno.com), DARb Cy3-conjugated donkey anti-rabbit (1:400, Jackson ImmunoResearch), and DaGt A647-conjugated donkey anti-goat (1:200, Thermo Fisher Scientific).

### Immunofluorescence image acquisition and analysis

Z-stack images were acquired using Leica Stellaris 8 laser-scanning confocal microscope (Leica Microsystems, Biomarker Kft. Budapest, Hungary) with HC PL APO CS2 63×/1.40 oil immersion objective in unidirectional scanning mode. AIS immunofluorescence was analyzed using custom scripts previously described(*28*) to determine the AIS’s length and its proximal and terminal points. Accordingly, spatial parameters were calculated by Euclidean distance formula using manually annotated points. Fluorescence intensity was then measured along a polyline connecting these points, capturing the full signal profile of the immunolabeled channels. AIS lengths were normalized by dividing into 10 bins (from proximal to distal). Ion channel immunoreactivity (Cy3) was measured in parallel with NeuN (A647) and beta-IV-spectrin (Alexa 488), and axonal fluorescence values were referenced to the averaged extracellular signal (250 pixels) of the corresponding cell.

### Statistical analysis

All statistical analysis was done in Python (3.9.21) using the Scipy stats module and the statsmodels package (see python environment YAML-file for exact version numbers). For all mixed-effects-models convergence of the model was checked. Comparisons between groups show mean (indicator) and 95% bootstrapped confidence intervals (whiskers. Since there are minor differences in recording condition and quality curation, we assessed whether data from the two datasets (AIBS and In-House recorded neurons) could be analyzed jointly. Prior to pooling AIBS and in-house recorded neurons for rise speed and capacitance comparisons we fitted a linear mixed-effects model (formula below) with dataset, layer and their interaction as fixed effects and donor as a random intercept (n = 122 cells from 40 donors). Neither the effect of dataset (rise speed: β = -8.1, p = 0.71; capacitance: β:-9.515, p=0.13) nor the dataset × layer interaction (rise speed: β = -24.6, p = 0.43; capacitance: β:11.513, p=0.18) was significant. Therefore, we concluded that there was no major influence of dataset on either rise speed or capacitance.

The following linear-mixed-effects formulas were used to account for dataset effects and nested-donor data.

Interaction models to check dataset effects on Rise Speed and capacitance:

*Rise speed/Capacitance ∼ c(dataset) * c(layer) + (1|donor)*

Additive model testing layer differences:

*Rise speed/Onset rapidity ∼ c(dataset) + c(layer) + (1|donor)*

Association models:

*Ordinate ∼ Abscissa + (1|donor)*

When analyzing NaV1.6 fluorescence intensity between layers (Fig. 4E) we first evaluated main effect of layer using a pooled LMER: *Intensity ∼ layer + (1|donor)*. Since this revealed a significant main effect (β=9.79, p<0.001) we performed a bin-specific extraction of estimates and SE from a full interaction model: *Intensity ∼ Layer *C(Bin) +(1|donor)*. Bin-specific layer contrasts were evaluated using Wald t-tests on linear combinations of model coefficients, and Benjamini-Hochberg false discovery rate (FDR) correction was applied across all ten bins.

### Computational modeling of human L2/3 morphologies

Conductance-based computational models were implemented using the NEURON simulation environment (*55*) in Python. Morphologies were selected from the Allen Institute for Brain Science cell-types database (*5*)(https://brain-map.org/our-research/cell-types-taxonomies/multimodal-characterization-of-individual-neurons). The large neuron was selected from a subset of reconstructions with the >80% total dendritic length (TDL; Specimen_ID: 576140393, TDL: 22359.4 µm), medium neuron was selected from 40-60% TDL subset (Specimen_ID: 689309060, TDL: 8696.14 µm) and the smallest neuron from the 10-20% TDL subset (Specimen_ID: 689300528, TDL: 4375.18 µm). Only neurons with full somato-dendritic reconstructions were considered. Human morphological characteristics were made active with, human optimized, sodium and potassium channels as well as HCN and passive conductance(*18*). In addition to a general Na -channel we introduced a low-threshold activated Na^+^ channel in the axon (NaAx, with half-activation voltage shifted by -7.17mV) to mimic NaV1.6 function. Conductance values were optimized using the BluePyOpt evolutionary routine to match electrophysiological recorded voltage traces(*33*) , representative voltage traces are shown in Fig. S2, (Optimized values: Table S1, Table S2). For all experiments temperature of the simulator was set to 34°C, axial resistance to 100Ω*cm and membrane capacitance to 1µF/cm^2^ for all. No variable time step integration was used (Cvode) for all simulations. Conductance values returned by evolutionary routine are displayed in Table S2. After optimization, models were transferred back into the NEURON simulation environment where systematically length and diameters were manipulated. Axon diameter tapering was set to a linear tapering fixed to a set ratio of 0.58 for all simulations. Max rise speed and AP timing were automatically calculated using the IPFX package (see Analysis of AP characteristics), onset rapidities were manually fitted similar to electrophysiological data (see Analysis of AP characteristics). Length x Diameter combinations were simulated on 96 CPU cores on a high-performance computing cluster. Local sensitivities to diameter (*S_D_*) and length (*S_L_*) were computed using finite differences across normalized spatial dimensions

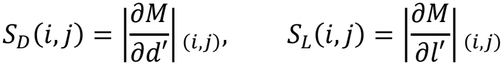

The pointwise Morphological Sensitivity Index (*S_f_*) was defined as the normalized contrast ratio between local sensitivities:

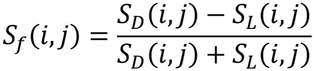

The overall sensitivity index for a given physiological feature was determined by taking the spatial mean across all *N* grid points:

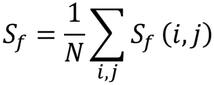

To account for potential parameter degeneracy and ensure our conclusions were not artifacts of a single optimized parameter set, we implemented a shuffled-parameter ensemble approach. By evaluating geometric thresholds across all optimized parameter sets (small, medium and large), we confirmed that morphological scaling imposes dominant, parameter-independent constraints on AP onset parameters (Fig. S5). To de-couple the effects of resistive coupling and changing total AIS current, we performed additional simulations with adjusted channel densities so that the total amount of current was kept equal (Fig. S6). Modeling results were visualized using Python packages: Matplotlib and Seaborn.

### Proximal axon morphology reconstruction

63x zoomed confocal images of biocytin visualized neurons were used for detailed axonal reconstruction. Axons were detected by selecting the aspiny neurites sprouting from the soma. Semi-automatic tracing (SNT: see Biocytin visualization of neurons and layer annotation) was used to trace the proximal part of the axon for a minimum length of 50µm from the soma. Diameters were manually tracked during reconstruction. Smooth tubular visualizations of the proximal axons were created using custom python scripts. For all reconstructions initial diameters were taken at 2.48µm from the soma and distal diameters at 30µm.

### Artificial Intelligence

Large language models (LLMS) were used to assist with optimizing and debugging analysis and simulation code, and to proofread the manuscript for spelling and grammar. No AI tools were used to generate scientific content or to interpret the results. All AI-assisted code and text were reviewed and verified by the authors, who take full responsibility for the content of this work.

### Data availability

Patch-Seq data used for the analyses in Fig 1, Fig 4, and Fig. S1 are publicly available at brain-map.org/explore/classes/multimodal-characterization(*5*, *56*): Human cortical expansion involves diversification and specialization of supragranular intratelencephalic-projecting neurons. Allen Institute for Brain Science (2020). Transcriptomic data (CPM counts are attached in a csv file (cpm_all_data.csv). All data and analysis code are uploaded to Zenodo and can be fin under 10.5281/zenodo.24468772. All modelling files are uploaded to https://modeldb.science/ TBD

## Supplemental figures

**Figure S1.**
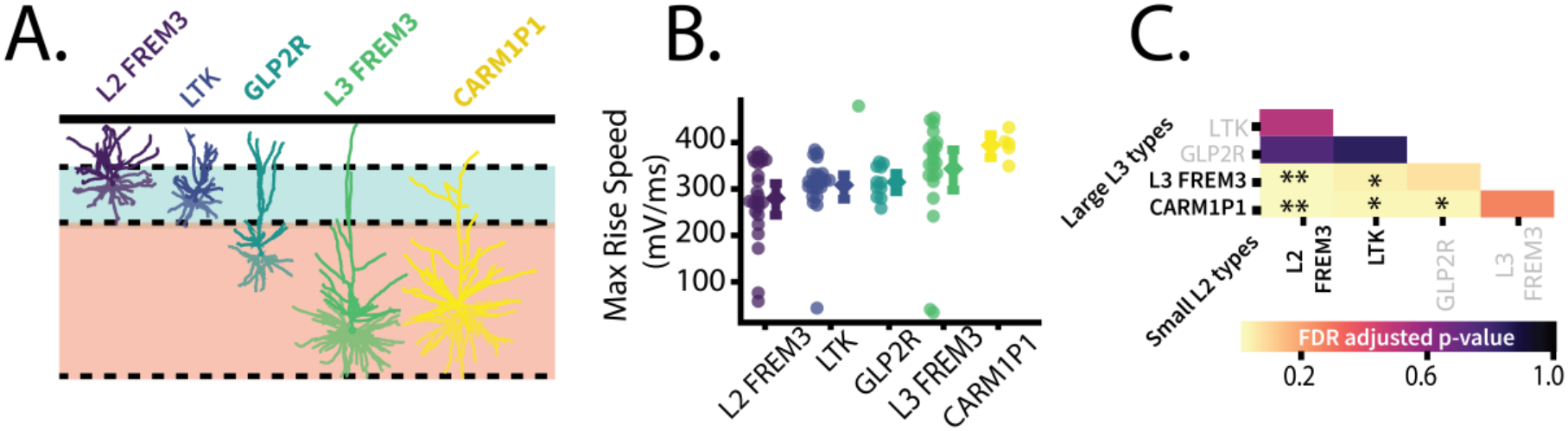
L3 transcriptomic types show increased AP rise speed. **(A)** Example gallery of L2/3 pyramidal transcriptomic types described in Berg et al. (2021). **(B)** Comparison of max rise speed between L2/3 transcriptomic types. Indicator and whiskers are mean +- 95 bootstrapped CI. (Kruskal-Wallis-test; H=21.75, p=0.00023) **(C)** Matrix indicating the post-hoc FDR-corrected p-values for transcriptomic comparison. Indicating L3 types differ from L2 types. But no differences are found within superficial or deep types.

**Figure S2.**
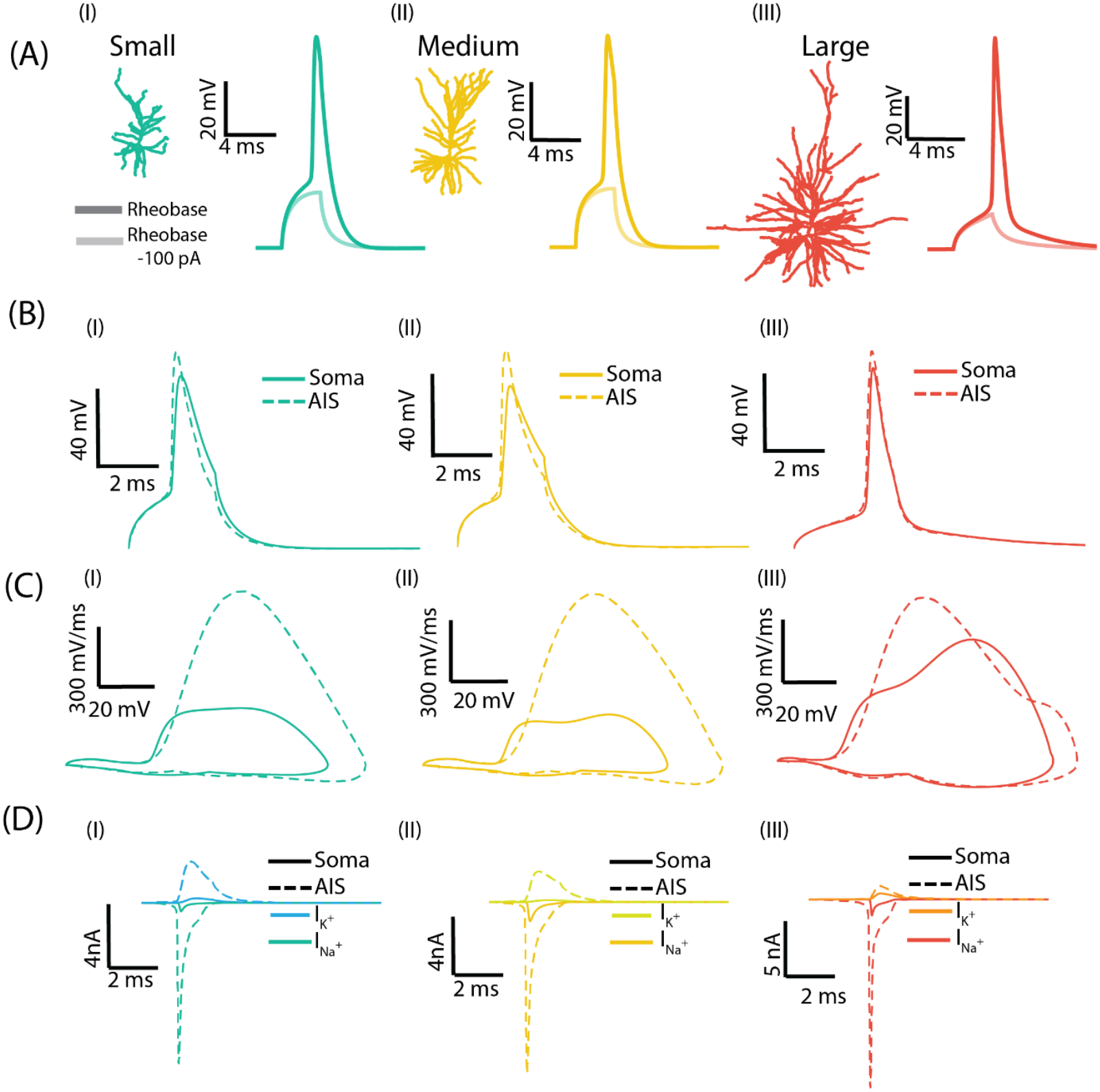
Optimized L2/3 morphology characteristics. **(A**) Voltage deflections for short supra- (rheobase) and sub-threshold (rheobase -100 pA) current injections for small, medium and large morphology models. **(B**) Example traces of voltage deflection following suprathreshold current injection evoking AIS (dotted) and somatic (solid) action potentials**. (C)** 1st derivative phase planes show distinct somatic (solid) action potential shapes for small, medium and large morphology models. Dotted lines 1st derivative action potentials measured in the AIS**. (D)** Somatic (solid) and AIS (dotted) sodium and potassium currents for the small (turquoise), medium (yellow) and large (red) morphology models.

**Figure S3.**
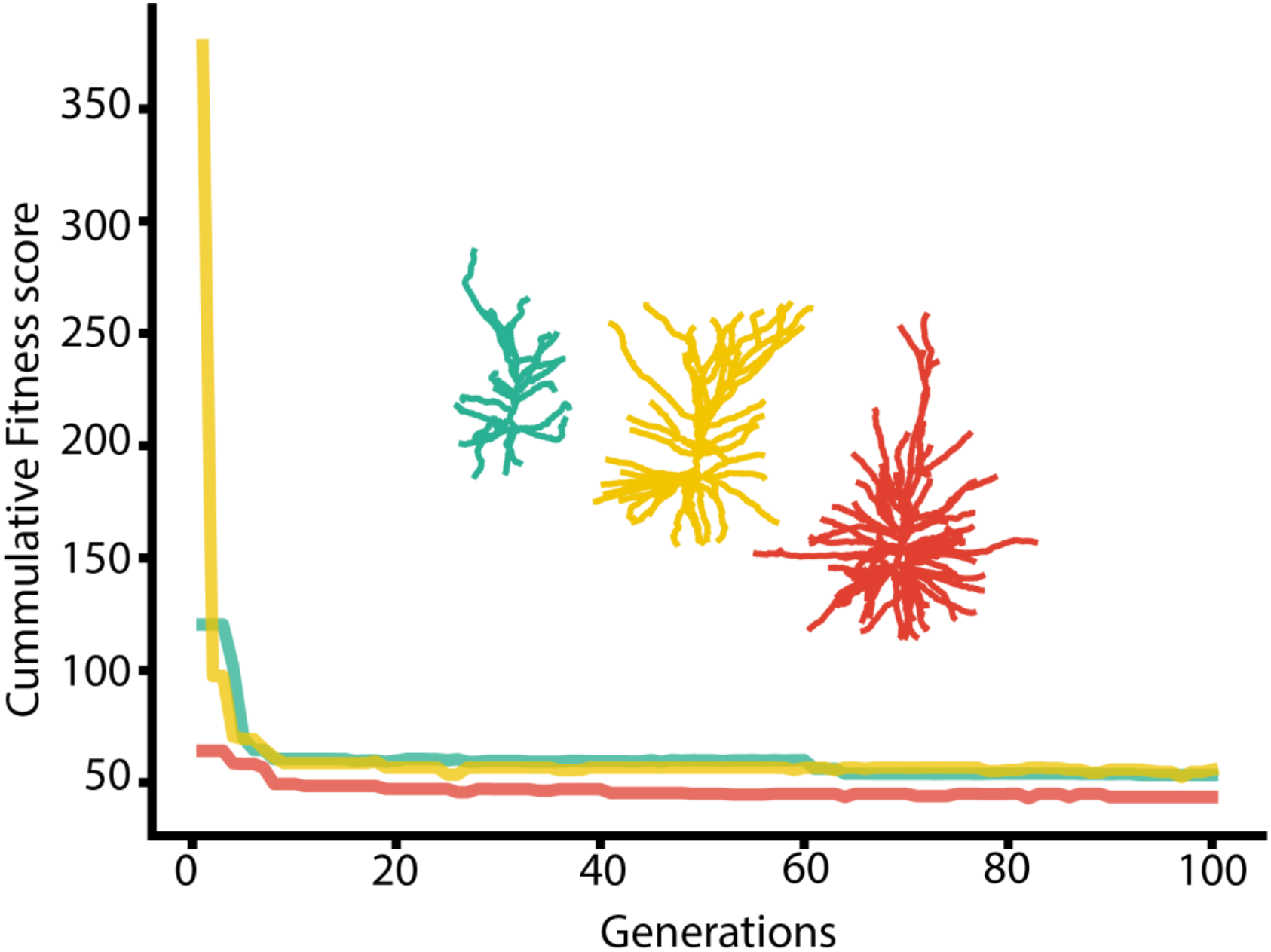
BluePyOpt evolutionary optimization curves. Displayed are the cumulative fitness score optimization scores for small (turquoise) medium (yellow) and large (red) morphologies.

**Figure S4.**
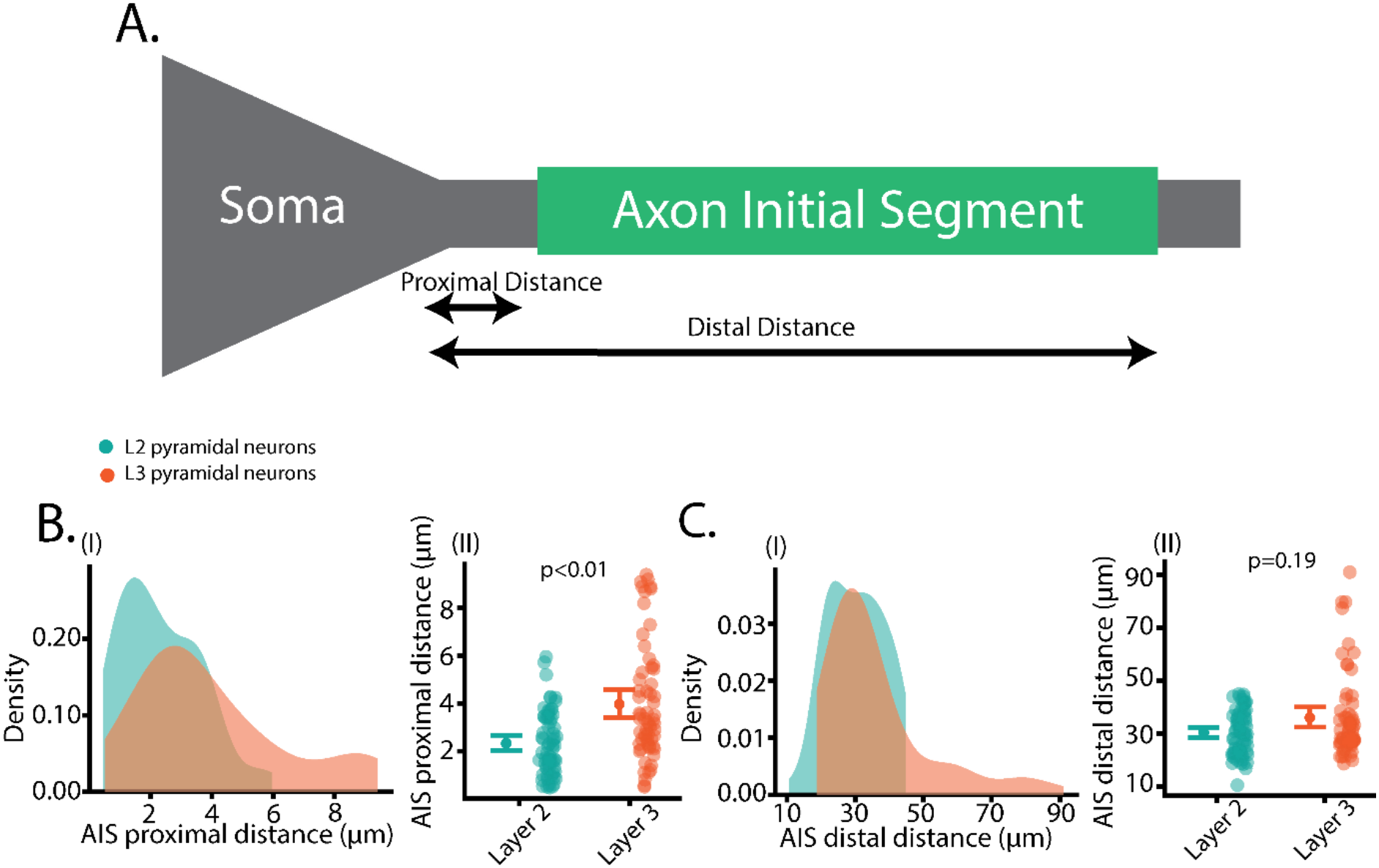
Proximal- and distal AIS soma distances. **(A**) Schematic representations of the proximal distance (soma to AIS onset) and the distal AIS distance (soma to AIS end). **(B)** (I) Kernel-density estimation of proximal AIS distances for both L2 (turquoise) and L3 (orange) pyramidal neurons. (II) Comparison of AIS proximal distance between L2 (turquoise) and L3 (orange) pyramidal neurons (Mann-Whitney-U test: U=1198.5, p=5.38e-05). Estimator + whiskers: mean +- 95% bootstrapped confidence intervals. L2 N=66, L3 N=62 **(C)** (I) Kernel-density estimation of distal AIS distances for both L2 (turquoise) and L3 (orange) pyramidal neurons. (II) Comparison of AIS distal distance between L2 (turquoise) and L3 (orange) pyramidal neurons (Mann-Whitney-U: U=1773.5, p=0.19). Estimator + whiskers: mean +- 95% bootstrapped confidence intervals.L2 N=66, L3 N=62

**Figure S5.**
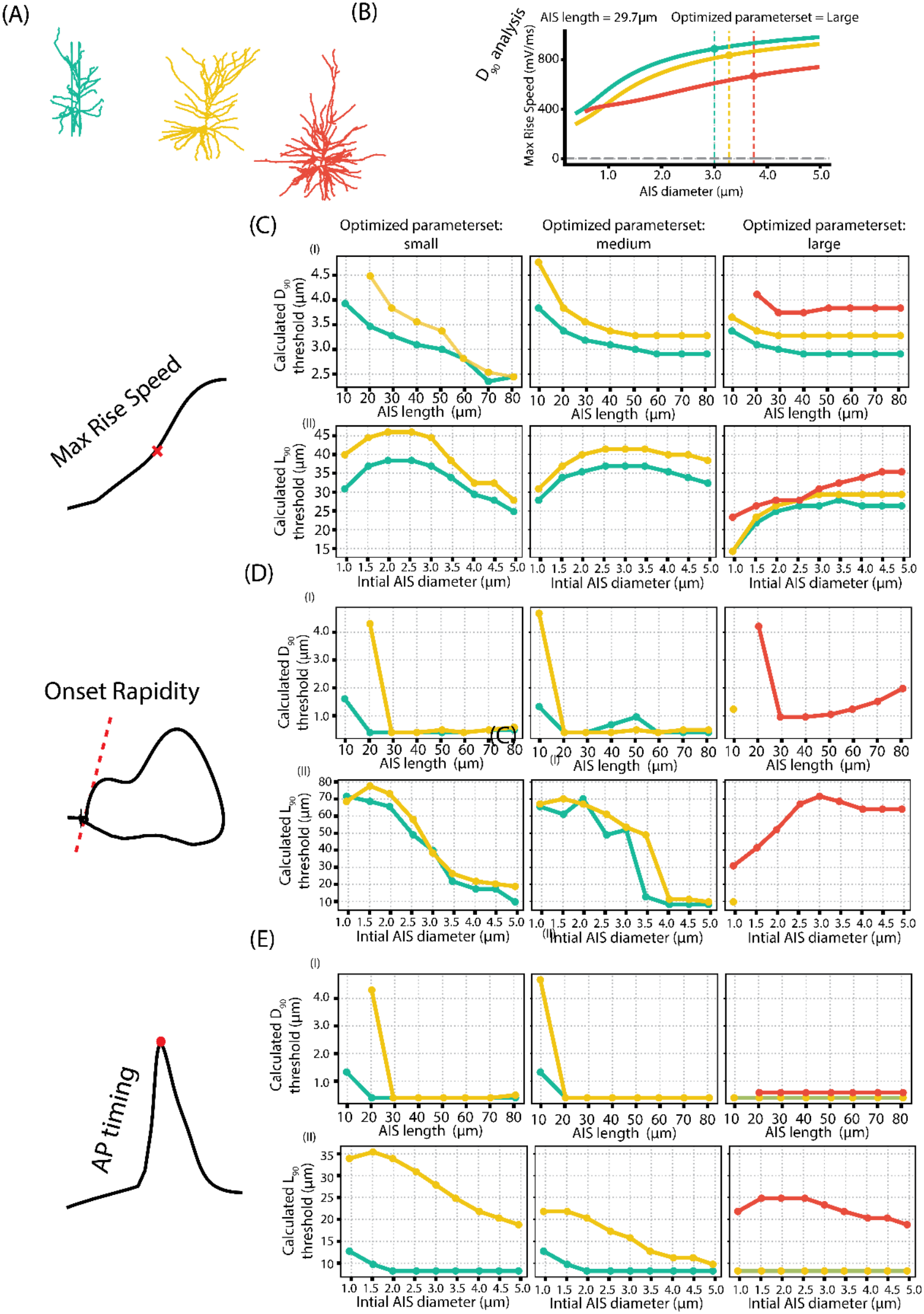
Parameter morphology swaps. **(A)** Schematic illustration, indicating the morphologies that were used for optimized parameter swaps. **(B)** Example of a 90^th^ percentile max rise speed parameter threshold (D_90_). Used for determining shifts in parameter sensitivity among model-morphology combinations. **(C)** (I) D_90_ curves of AP rise speed for small (turquoise), medium (yellow) and large (red) morphologies with small (left), medium (middle) and large (right) optimized parameter sets. Absence of large morphology in small and medium parameter sets (left and middle) is due to lack of AP firing. (II) L_90_ curves of AP rise speed for small (turquoise), medium (yellow) and large (red) morphologies with small (left), medium (middle) and large (right) optimized parameter sets. Absence of large morphology in small and medium parameter sets (left and middle) is due to lack of AP firing. **(D)** (I) D_90_ curves of AP onset rapidity for small (turquoise), medium (yellow) and large (red) morphologies with small (left), medium (middle) and large (right) optimized parameter sets. Absence of large morphology in small and medium parameter sets (left and middle) is due to lack of AP firing. (II) L_90_ curves of AP onset rapidity for small (turquoise), medium (yellow) and large (red) morphologies with small (left), medium (middle) and large (right) optimized parameter sets. Absence of large morphology in small and medium parameter sets (left and middle) is due to lack of AP firing. (**E)** (I) D_90_ curves of AP timing for small (turquoise), medium (yellow) and large (red) morphologies with small (left), medium (middle) and large (right) optimized parameter sets. Absence of large morphology in small and medium parameter sets (left and middle) is due to lack of AP firing. (II) L_90_ curves of AP timing for small (green), medium (yellow) and large (red) morphologies with small (left), medium (middle) and large (right) optimized parameter sets. Absence of large morphology in small and medium parameter sets (left and middle) is due to lack of AP firing

**Figure S6.**
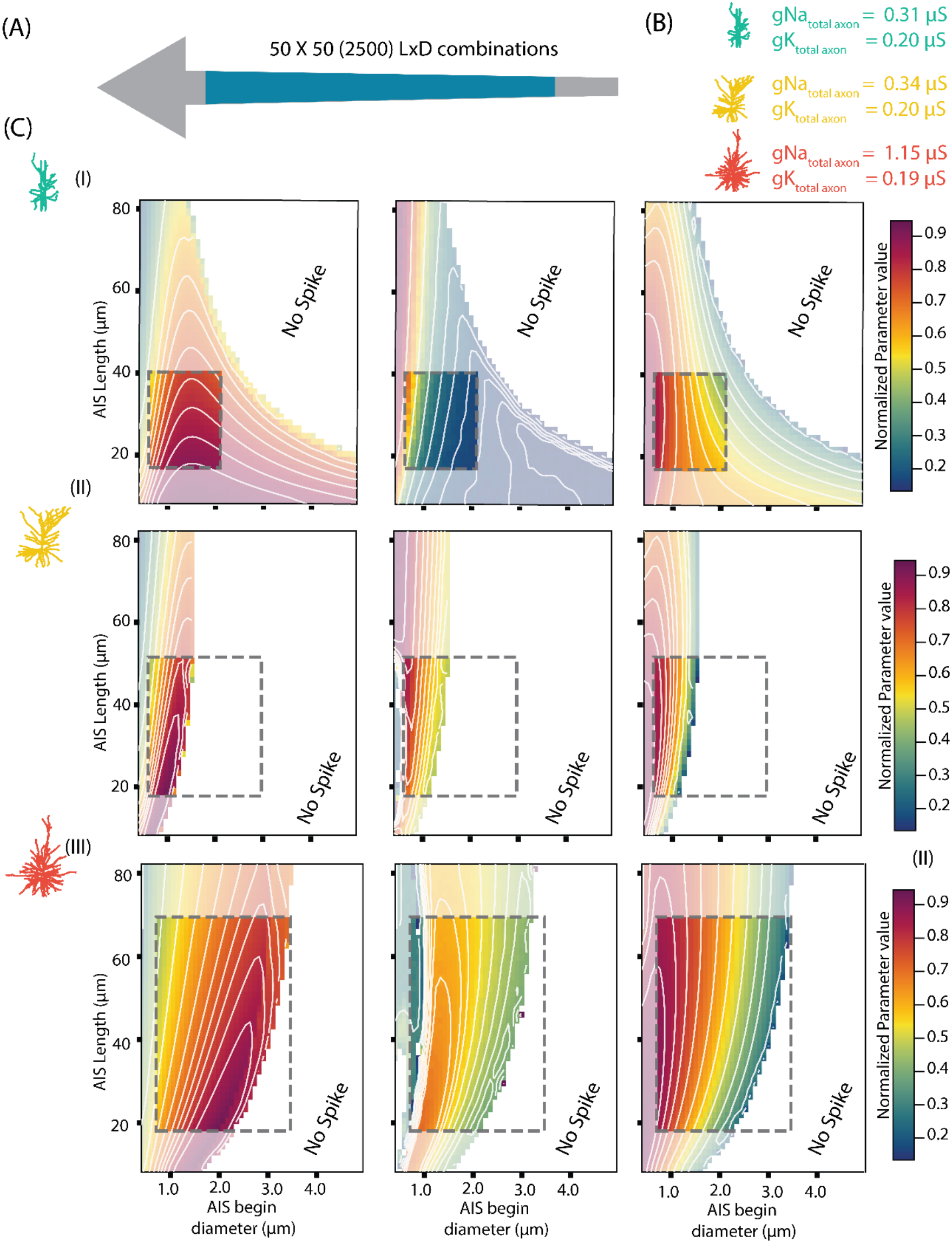
AIS morphometry parameter space exploration with constant total VGC conductance. **(A)** Schematic illustration, indicating the design of 50 length x 50 diameter combinations. **(B)** Total axonal conductance that was constant for each diameter x length combination. Values were calculated from a default L=25 µm x D_Large_ = 1.95µm, D_Medium_= 0.84 µm, D_small_= 0.80 µm AIS. **(C)** (I) parameter space exploration for the small morphology human model. Grey box indicates physiological range for small human L2/3 pyramidal AIS. White area indicates failed spiking. Color codes are normalized parameters (1 max, 0 min) (II) parameter space exploration for the medium morphology human model. Grey box indicates physiological range for medium human L2/3 pyramidal AIS. White area indicates failed spiking. Color codes are normalized parameters (1 max, 0 min). (III) parameter space exploration for the large morphology human model. Grey box indicates physiological range for large human L2/3 pyramidal AIS. White area indicates failed spiking. Color codes are normalized parameters (1 max, 0 min)

**Table S1:** Evolutionary optimized feature sets (bold AP onset kinetics)

| **Feature** | **Small (aim/optimized value)** | **Medium (aim/optimized value)** | **Large (aim/optimized value)** |
|---|---|---|---|
| *Rheobase*<br>AP half-width (ms) | 0.79 / 0.79 | 0.89 / 0.89 | 0.69 / 0.59 |
| *Rheobase*<br>AP peak amplitude (mV) | 48.35 / 8.81 | 38.05 / 0.90 | 38.69 / 21.96 |
| *Rheobase*<br>AP Spike Count | 1 / 1 | 1 / 1 | 1 / 1 |
| *Rheobase*<br>After hyperpolarization depth (mV) | -50.0 / -75.20 | -49.75 / -75.06 | -50.88 / -73.76 |
| ***Rheobase***<br>**Phase Slope Max (mV/ms)** | **230.67 / 230.72** | **188.73 / 199.42** | **347.10 / 342.06** |
| ***Rheobase***<br>**Peak Upstroke (mV/ms)** | **221.10 / 220.95** | **180.55 / 180.32** | **317.85 / 316.80** |
| *Rheobase*<br>Peak Downstroke (mV/ms) | -99 / -77 | -85.54 / -75.39 | -107.44 / -104.23 |
| *Rheobase*<br>Time to first spike (ms) | 3.60 / 2.70 | 3.69 / 2.49 | 3.39 / 3.19 |
| ***Rheobase***<br>**AP phaseslope (ms<sup>-1</sup>)** | **8.10 / 9.50** | **7.63 / 8.52** | **14.16 / 14.78** |
| *Rheobase*<br>AP rise rate (mV/ms) | 115.32 / 113.0 | 96.57 / 103.66 | 171.32 / 190.19 |
| *Rheobase*<br>AP rise time (ms) | 0.70 / 0.50 | 0.79 / 0.50 | 0.50 / 0.40 |
| *Rheobase*<br>AP begin voltage (mV) | -32.37 / -47.69 | -39.20 / -50.96 | -46.96 / -54.12 |
| ***Rheobase***<br>**Axon Spike Count** | **1 / 1** | **1 / 1** | **1 / 1** |
| *Rheobase*<br>Axon After hyperpolarization depth (mV) | -65.0 / - 75.28 | -65 / -75.13 | -65 / -73.76 |
| *Rheobase*<br>Axon Peak Upstroke (mV/ms) | 1000 / 308.41 | 1000 / 299.32 | 1000 / 342.92 |
| *Rheobase*<br>Axon AP peak (mV) | 60 / 22.08 | 60 / 18.90 | 60 / 32.16 |
| *Rheobase*<br>AIS -Soma timing (ms) | 0.3 / 0.17 | 0.3 / 0.15 | 0.3 / 0.20 |
| *Rheobase -100 pA*<br>Spike Count | 0 / 0 | 0 / 0 | 0 / 0 |
| *Rheobase -100 pA*<br>Maximum Voltage (mV) | -55 / -52.86 | -55 / -53.84 | -55 / -57.63 |
| *Rheobase -100 pA*<br>Axon Spike Count | 0 / 0 | 0 / 0 | 0 / 0 |
| *Rheobase -100 pA*<br>Axon Maximum Voltage (mV) | -55 / -53.26 | -55 / -53.41 | -55 / -56.65 |

**Table S2:** Optimized model parameters.

| **Parameter** | **Small** | **Medium** | **Large** |
|---|---|---|---|
| g_pas soma | 0.0008337 S/cm<sup>2</sup> | 0.0008727 S/cm<sup>2</sup> | 0.0006726 S/cm<sup>2</sup> |
| g_pas basal | 0.0009463 S/cm<sup>2</sup> | 0.0009979 S/cm<sup>2</sup> | 0.0001390 S/cm<sup>2</sup> |
| g_pas apical | 0.0005964 S/cm<sup>2</sup> | 0.0009821 S/cm<sup>2</sup> | 0.0002968 S/cm<sup>2</sup> |
| g_pas axonal | 0.0009032 S/cm<sup>2</sup> | 0.0007980 S/cm<sup>2</sup> | 0.0006644 S/cm<sup>2</sup> |
| g_bar Na soma | 168.71 pS/µm<sup>2</sup> | 374.22 pS/µm<sup>2</sup> | 625.11 pS/µm<sup>2</sup> |
| g_bar Na basal | 84.42 pS/µm<sup>2</sup> | 76.34 pS/µm<sup>2</sup> | 11.60 pS/µm<sup>2</sup> |
| g_bar Na apical | 96.25 pS/µm<sup>2</sup> | 12.31 pS/µm<sup>2</sup> | 51.76 pS/µm<sup>2</sup> |
| g_bar Na axonal | 4596.77 pS/µm<sup>2</sup> | 4382.37 pS/µm<sup>2</sup> | 4827.70 pS/µm<sup>2</sup> |
| g_bar NaAx axonal | 315.31 pS/µm<sup>2</sup> | 681.90 pS/µm<sup>2</sup> | 2676.66 pS/µm<sup>2</sup> |
| g_bar K soma | 396.84 pS/µm<sup>2</sup> | 307.69 pS/µm<sup>2</sup> | 842.91 pS/µm<sup>2</sup> |
| g_bar K basal | 75.16 pS/µm<sup>2</sup> | 86.01 pS/µm<sup>2</sup> | 29.09 pS/µm<sup>2</sup> |
| g_bar K apical | 96.55 pS/µm<sup>2</sup> | 86.46 pS/µm<sup>2</sup> | 43.56 pS/µm<sup>2</sup> |
| g_bar K axonal | 3211.72 pS/µm<sup>2</sup> | 3036.12 pS/µm<sup>2</sup> | 1228.40 pS/µm<sup>2</sup> |
| Diameter axonal | 0.81 µm | 0.84 µm | 1.95 µm |
| g_bar Ih soma | 1.85 pS/µm<sup>2</sup> | 0.77 pS/µm<sup>2</sup> | 5.44 pS/µm<sup>2</sup> |
| g_bar_ h basal | 1.43 pS/µm<sup>2</sup> | 0.96 pS/µm<sup>2</sup> | 7.91 pS/µm<sup>2</sup> |
| g_bar Ih apical | 8.18 pS/µm<sup>2</sup> | 7.84 pS/µm<sup>2</sup> | 9.70 pS/µm<sup>2</sup> |
| g_bar Ih axonal | 7.94 pS/µm<sup>2</sup> | 3.97 pS/µm<sup>2</sup> | 3.73 pS/µm<sup>2</sup> |

